# Small Microplastics in the Human Distal Lung: Burden, Physicochemical Characteristics, and Exploratory Transcriptomic Associations

**DOI:** 10.64898/2026.12.09.772341

**Authors:** Joan Marti-Munoz, Marta Zapata-Ortega, Vincent Geudens, Charlotte Hooft, Pieterjan Kerckhof, Giuseppe Deiuliis, Robin Vos, Stephanie Everaerts, Laurens J. Ceulemans, Wim A. Wuyts, Abhay Pandit, Bart M. Vanaudenaerde, David Morris, Dimitri D. Deheyn, Naftali Kaminski

## Abstract

**Rationale:** Small microplastics (sMP) are ubiquitous environmental contaminants that can reach the human respiratory tract, but their accumulation and potential biological effects in human lung tissue remain poorly understood.

**Objectives:** To characterize sMP burden and physicochemical properties in human distal lung tissue in pulmonary disease and aged individuals, and to determine transcriptomic associations.

**Methods:** sMP burden was assessed in distal lung tissues from 15 non-diseased, 15 idiopathic pulmonary fibrosis (IPF), 10 chronic obstructive pulmonary disease (COPD), and 8 young and 8 aged non-diseased individuals. Intrinsic autofluorescence was used for sMP identification and quantification, followed by infrared spectroscopic and electron microscopic characterization. Bulk RNA sequencing was performed in 16 non-diseased lung samples and examined by qPCR and immunohistochemistry.

**Measurements and Main Results:** sMP ranged from 15–2,654 particles per 15.3±7.0 mg of dry tissue, with comparable burdens in non-diseased 440(207–504), IPF 290(210–605), and COPD 146(113–206) lungs, and between young 1,496(1,206–1,962) and aged 1,374(1,314–1,572) non-diseased individuals. Nylon (22.8%), acrylonitrile butadiene styrene (19.1%), and chloroprene rubber (14.8%) were the dominant polymers. sMP had a median width of 11.3(6.8–16.8) μm, with 18.8% classified as long fibers. Increasing sMP burden was nominally associated with decreased vascular–basement membrane and increased NK-cell/neutrophilic transcriptomic signatures, *COL18A1*, *PDE4B* and *TM4SF1* showed the strongest individual associations.

**Conclusions:** Environmentally accumulated sMP are prevalent and chemically heterogeneous in human distal lung tissues and show transcriptomic associations involving vascular and NK-cell/neutrophilic signatures. The findings provide evidence of biological alterations and highlight the need for approaches capable of spatially linking sMP with transcriptomic data.

## INTRODUCTION

Small microplastics (sMP), which encompass particle sizes from 1 to < 100 µm,^1^ are ubiquitous environmental contaminants generated through the degradation of plastic products and released directly from synthetic materials during their production, use, and disposal.^2^ Their small size and persistence facilitate widespread environmental distribution and human exposure through multiple routes,^3^ including inhalation.^4^ Airborne sMP encompass a highly heterogeneous mixture of polymer types, morphologies, and sizes, ranging from irregular fragments to fibers, and their physicochemical properties may influence their deposition, persistence, and interactions with biological tissues.^5,6^ Although the respiratory tract represents a major interface with airborne contaminants, the extent to which sMP accumulate within the human lung and their potential biological implications remain poorly understood.

Recent studies have demonstrated the presence of sMP in human lung tissue,^7–9^ providing direct evidence that inhaled plastic particles can reach and persist within the distal respiratory tract. However, their characterization remains limited, particularly in relation to their polymer composition, morphology, and dimensions within human tissues. Importantly, environmental sMP differ substantially from the uniform particles frequently used in experimental exposure models, which are often selected according to a predefined polymer type, size, and shape.^10^ The physicochemical heterogeneity of sMP recovered from human lung tissue may therefore be relevant to their biological effects, while conventional approaches to particle detection and characterization can be challenged by the small size, irregular morphology, and optical properties of sMP within complex biological matrices.^11,12^ In addition, whether pulmonary sMP burden differs according to respiratory disease or aging remains poorly characterized.

The biological effects of sMP in the human lung are also largely unresolved. Experimental studies have implicated sMP in inflammatory, oxidative, epithelial, endothelial, and tissue-remodeling responses,^13–15^ but evidence from human tissues remains scarce. In particular, few studies have investigated whether the burden of environmentally accumulated sMP in human lung tissue is associated with molecular alterations.^8,16,17^ Transcriptomic approaches^18–20^ provide an opportunity to identify biological processes associated with sMP burden at the cellular level and may reveal alterations that are not apparent from histopathological assessment alone.

In the present study we investigated the presence, burden, and physicochemical characteristics of sMP in human distal lung tissue across non-diseased, idiopathic pulmonary fibrosis (IPF), and chronic obstructive pulmonary disease (COPD) donors, and compared sMP burden between young and aged non-diseased individuals. Intrinsic particle autofluorescence was used as the approach for sMP visualization and quantification,^1,21^ followed by infrared spectroscopic and electron microscopic characterization of representatively selected particles to define their polymer composition, morphology, and dimensions. The association between increasing sMP burden and bulk transcriptomic changes in non-diseased lung tissue was then investigated, and selected targets were examined by qPCR and immunohistochemistry.

## METHODS

Further details are provided in the Supplementary methods.

### Patient cohorts

Frozen human distal lung tissues from 56 donors were obtained from three different cohorts: US Disease cohort (5 Controls and 5 IPF), Belgium Disease cohort (10 Controls, 10 IPF, and 10 COPD), and Belgium Aging cohort (8 young [20–42 years] and 8 old [70–88 years] Controls). US samples were obtained through the NHLBI Lung Tissue Research Consortium from pulmonary resections (Controls) and surgical biopsies (IPF). Belgium samples were obtained through the University Hospitals Leuven (Ethical approval S63978, S70144) from declined donor lungs unused for transplantation for reasons unrelated to lung disease (for Controls), and explanted lungs (for IPF and COPD). Diagnoses were confirmed by multidisciplinary teams and linked to the sample metadata after analysis. Samples were otherwise processed blind.

### sMP isolation and quantification

Similar volumes of lung tissue across cohorts were oven-dried, weight and digested in 20% KOH following standard procedures^22^ and passed through 0.6-µm-pore-size fiberglass filters. sMP retained on filters were imaged using a Nikon SMZ 1800 stereomicroscope with 360–380 nm excitation and a >415-nm long-pass emission filter. The images were processes through an AI algorithm (MapPie™, AxonJay.com) that counted fluorescent particles. The procedure follows the established GlowTech method.^1,21^

### Quantum cascade laser infrared (QCL-IR) characterization

162 sMP detected by Glowtech were selected across samples and transferred onto reflective-coated Kevley® slides. Particles were analyzed in a Spero® QCL-IR spectral imaging system (Daylight Solutions Inc.), with IR spectra acquired over the 950–1,800 cm⁻¹ range. Spectra were compared against reference spectra from 23 synthetic virgin polymers (PolymerKit 1.0; Hawai‘i Pacific University) and seven raw textile fibers (Lenzing AG and Archroma).

### Scanning electron microscopy (SEM) morphological analysis

48 sMP from the Kevley® slides were sputter-coated with gold–palladium and imaged in a Zeiss EVO 10 SEM. Particle width and length were measured on ImageJ (v.1.54p), and aspect ratios were calculated.

### Bulk RNA-seq library preparation and sequencing

Total RNA extracted from the Belgium Aging cohort underwent ribosomal and globin RNA depletion, followed by strand-specific cDNA library preparation, adapter ligation, PCR amplification, library quantification, and fragment-size assessment. Libraries were sequenced on an Illumina NovaSeq X Plus using 100-bp paired-end reads, targeting 35 million passing-filter clusters per sample. Base calling and demultiplexing were performed using Illumina RTA4 and BCL Convert software to generate FASTQ files.

### Sequencing data processing and analysis

FASTQ files were processed using Partek Flow (Illumina). Briefly, reads were quality-trimmed and aligned to the human hg38 reference genome using STAR v2.7.8a, and gene-level counts were generated using Ensembl release 115 annotations. Associations between increasing sMP burden and gene expression were assessed using DESeq2 adjusting for age and sex. Nominal *P*-values <0.05 were used to identify exploratory candidate genes. Candidate genes were submitted to STRING (version-12-5.string-db.org) for protein–protein interaction (PPI) network enrichment analysis. Heatmaps showing positive and negative associations with sMP burden were generated using gene-wise Z-scores. Genes from the young donors were selected for examination based on nominal *P*-values, linear regression coefficients (R²), and geometric mean expression counts.

### qPCR validation

Selected genes were examined using TaqMan™ probes on a QuantStudio™ 6 Pro Real-Time PCR System (Applied Biosystems).

### Immunohistochemistry (IHC)

Young donor samples were fixed, paraffin-embedded, sectioned, and stained with antibodies against COL18A1, PDE4B, and TM4SF1. Immunoreactivity was visualized using 3,3’-diaminobenzidine (DAB) chromogenic reaction with HRP-conjugated secondary antibodies. Sections were scanned in an Aperio AT2 scanner (Leica), and images analyzed on ImageJ (v.1.54p) for DAB quantification.

### Statistics

Data are presented as medians with first and third quartiles (Q1, Q3). Data distributions were assessed for normality, and parametric or non-parametric tests were selected accordingly. Specific statistical details are indicated in the figure captions.

## RESULTS

### sMP autofluorescence enables detection following digestion of biological matter and reveals substantial and variable burdens in human distal lungs

sMP in distal lung tissues from 56 different donors exhibited autofluorescence upon excitation at 360–380 nm, using a long-pass emission filter (>415 nm), enabling their detection and quantification following digestion of the biological organic matter (**Figure 1A–C**). MagPie™ counting revealed substantial variability in sMP burden, ranging from 15 to 2,654 particles per 15.3 ± 7.0 mg of dry lung tissue, with a median(Q1–Q3) of 461(169–995) particles (**Figure 1D**). Procedural blanks containing no tissue showed negligible background contamination, with 13–38 sMP detected across eleven blank samples (**Figure 1A,D**).

**Figure 1.**
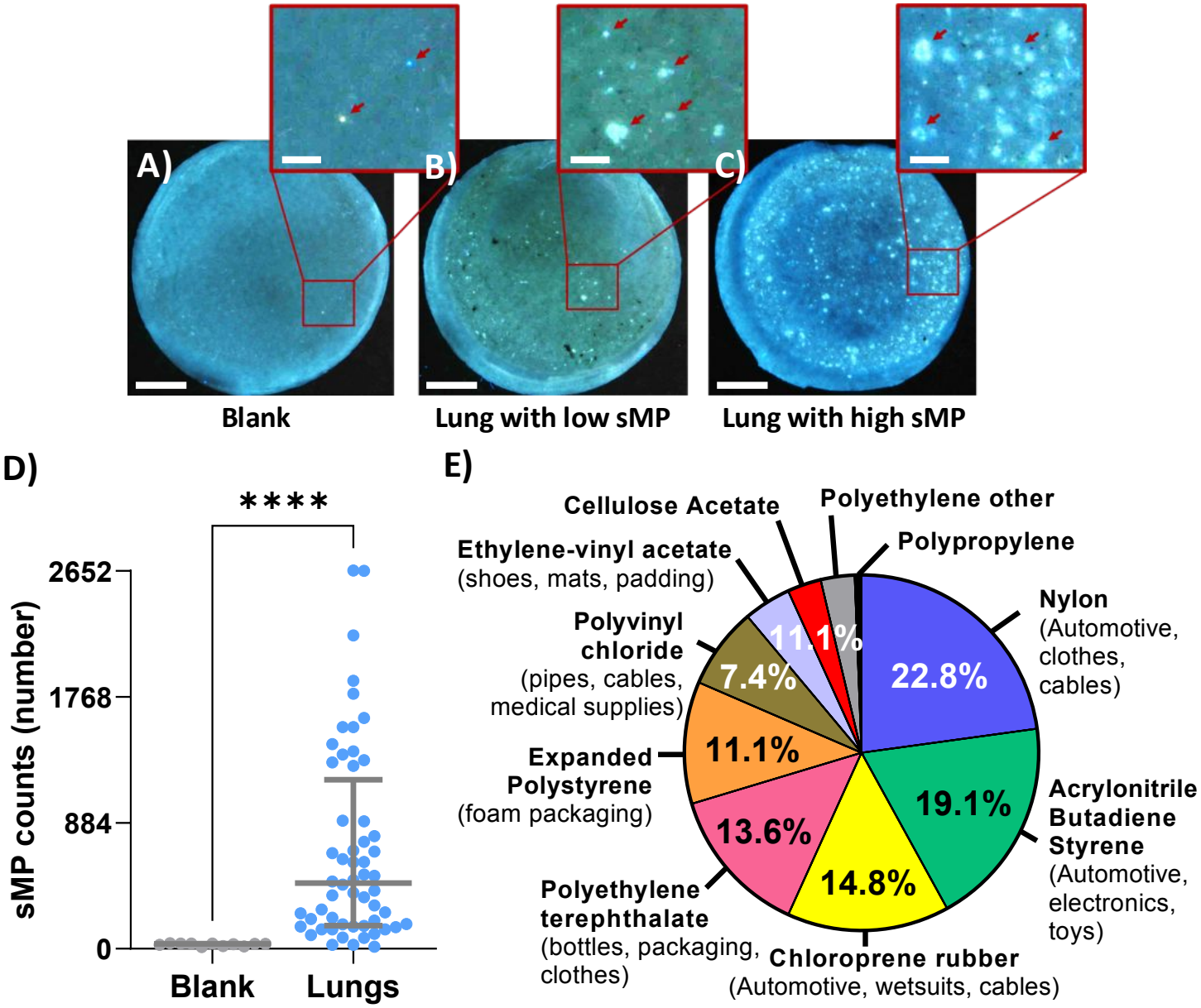
Quantification and polymeric composition of sMP recovered from distal lung tissue. Representative images of **(A)** a blank, **(B)** a lung sample containing a low number of sMP, and **(C)** a lung sample containing a high number of sMP following digestion of the biological organic matter and filtration. sMP (arrows) were detected by native autofluorescence using 360–380 nm excitation and a >415 nm long-pass emission filter. Scale bars: 5 mm (overview) and 1 mm (magnified images). **(D)** sMP counts in blanks (n = 11) and lung samples (n = 56). For each lung sample, 15.3±7.0 mg of dry distal lung tissue was digested. Data are presented as medians and first and third quartiles (Q1–Q3). Statistical significance was assessed using the Mann–Whitney U test (*P* < 0.0001; ****). **(E)** Relative abundance of polymer types identified by QCL-IR spectroscopy of 162 sMP recovered from lung samples, together with their main industrial applications. Spectra were matched against 23 synthetic virgin polymers and 7 textile fiber reference standards.

### QCL-IR analysis identifies a diverse polymeric mixture dominated by nylon, ABS, and chloroprene rubber

QCL-IR analysis of 162 sMP emitting autofluoresence revealed a diverse polymer composition, with a wide range of industrial applications. Nylon (PA66/6) was the most frequently identified polymer (22.8%), followed by acrylonitrile butadiene styrene (ABS; 19.1%), chloroprene rubber (Neoprene; 14.8%), polyethylene terephthalate (PET; 13.6%), expanded polystyrene (PS; 11.1%), polyvinyl chloride (PVC; 7.4%), ethylene-vinyl acetate (EVA; 4.3%), cellulose acetate (3.1%), other polyethylene types (PE; 3.1%), and polypropylene (PP; 0.6%) (**Figure 1E**).

### Morphological analysis reveals a broad range of sMP sizes and shapes compatible with aerosol inhalation, with modest elongation and a small proportion of long fibers

SEM images of 48 sMP qualitatively revealed predominantly irregular, sharp-edged morphologies, consistent with fragmentation, as well as occasional surface features suggestive of smaller sMP agglomeration or mineral deposition (**Figure 2A**). Image analysis showed widths ranging from 1.9 to 49.6 µm, with a median of 11.3(6.8–16.8) µm, and lengths from 4.6 to 195.4 µm, with a median of 26.5(16.4–38.6) µm (**Figure 2B**). The aspect ratio ranged from 1.0 to 40.6, with a median of 2.1(1.3–4.3), including 18.8% of long fibers with aspect ratios > 8 (**Figure 2C**).

**Figure 2.**
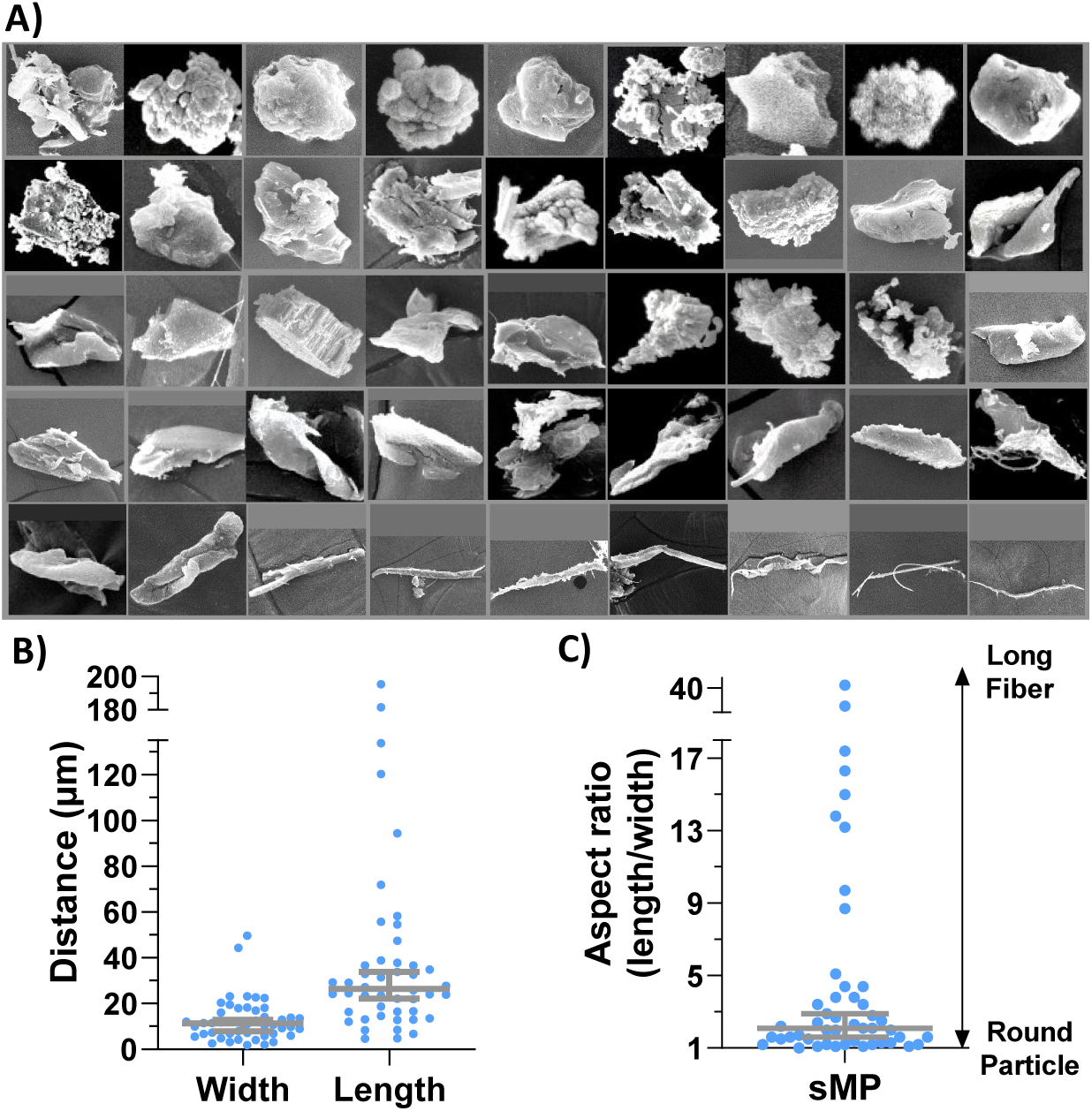
Morphological characterization and size distribution of sMP. **(A)** Representative scanning electron microscopy (SEM) images of 45 sMP extracted from lung samples, ranked in ascending order of aspect ratio to illustrate the morphological diversity and representative dimensions of the sMP. **(B)** Width, length and **(C)** aspect ratios of the sMP (n = 48), measured in ImageJ. Higher aspect ratios indicate greater particle elongation. Data are presented as medians (Q1–Q3).

### sMP burdens are comparable across non-diseased, IPF, and COPD donors and between young and aged non-diseased individuals

In the US disease cohort, no significant difference in sMP burden was observed between Control 210(160–449) and IPF 256(28–593) donors (**Figure 3A**). Similarly, in the Belgium disease cohort, sMP burden showed a modest, non-significant decreasing trend (*P* = 0.0958) across Control 440(207–504), IPF 290(210–605), and COPD 146(113–206) donors. In the Belgium aging cohort, no significant difference was observed between young 1,496(1,206–1,962) and old individuals 1,374(1,314–1,572) (**Figure 3B**). No significant differences in biological sex, smoking history, or year of sample collection were observed within the respective cohorts, and age was balanced in the US and Belgium disease cohorts (**Table S1**). In covariate-adjusted analyses, sMP burden showed modest decreasing trends with disease status and age in the Belgium cohorts, whereas a positive association with year of sample collection was observed in the Belgium aging cohort (**Figure S1**).

**Figure 3.**
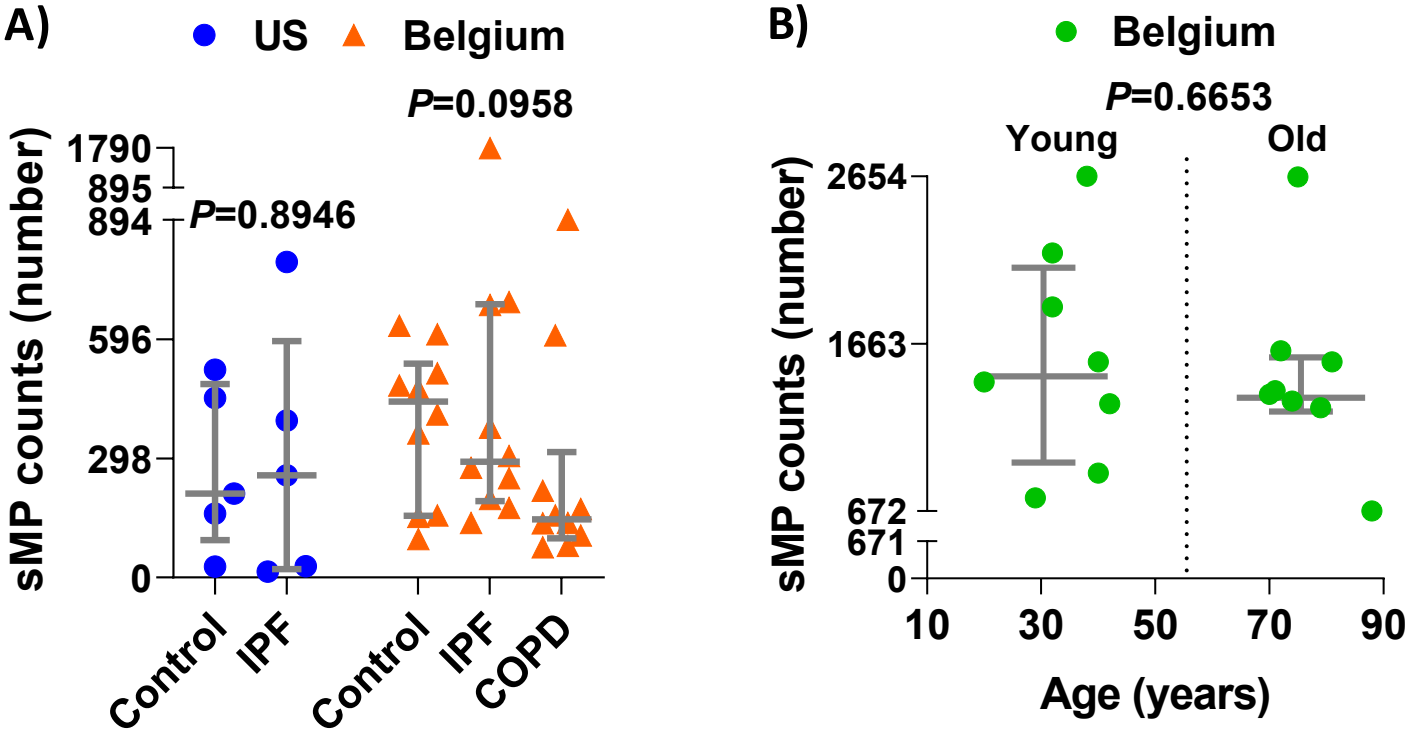
Comparison of sMP burden across pulmonary disease and aging cohorts. sMP burden in **(A)** the US disease cohort (5 controls and 5 IPF donors) and Belgium disease cohort (10 controls, 10 IPF, and 10 COPD donors), and **(B)** the Belgium aging cohort (8 young and 8 older control donors). Groups within each cohort were matched for biological sex, age (disease cohort), smoking history, and year of sample collection. Statistical comparisons were performed using an unpaired *t*-test (*P* = 0.8946), a Kruskal–Wallis test (*P* = 0.0958), and a Mann–Whitney U test (*P* = 0.6653). Data are presented as medians with (Q1–Q3).

### Bulk RNA-seq identifies exploratory endothelial/epithelial and NK-cell/neutrophilic transcriptomic associations with sMP burden

Bulk RNA-seq analysis of the Belgium aging cohort identified 482 genes negatively and 735 genes positively associated with sMP burden at nominal *P* < 0.05 after adjusting for age and sex (**Figure 4A**). However, only *COL18A1* remained significant after correction for multiple testing. Quality assessment indicated high-quality sequencing data, with efficient read alignment and gene annotation (**Figure S2**). PPI network enrichment analysis of the negatively associated genes identified clusters involving endothelial/vascular homeostasis (*COL18A1, SELE, TM4SF1, LIPG, PLVAP, APLN*)^23–25^, stromal/epithelial repair (*PI15, GREM2, IGFBP4, WNT7B, AREG, FGF7*)^26–28^, and cellular stress and metabolic adaptation (*PDE4B, ARRDC4, PUS10*)^29–31^. In contrast, positively associated genes formed clusters related to NK/T-cell cytotoxicity (*NCR1, FGFBP2, KIR2DS4, GNLY, KLRD1, PRF1*)^32,33^, neutrophilic responses (*FOLR3, ELANE, DEFA1B, AZU1, BPI, CYP4F3*)^34,35^, and cytoskeletal organization (*DES, CNN1, OBSCN*)^36,37^ (**Figure S3**). Notably, genes negatively associated with sMP burden had higher geometric mean expression levels than genes positively associated (**Figure S4**).

**Figure 4.**
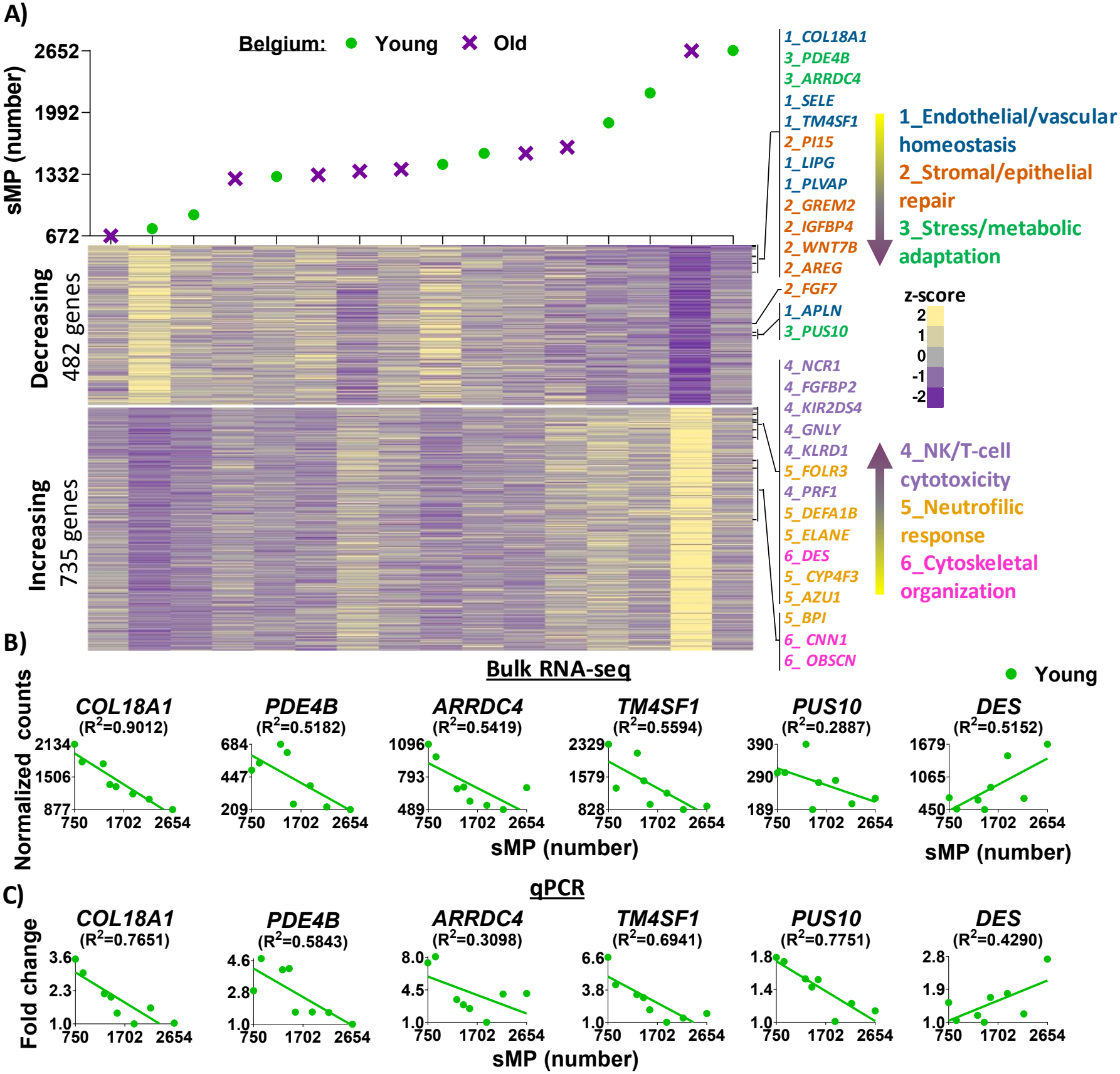
Exploratory transcriptomic associations with sMP burden in control lung donors. **(A)** Bulk RNA-seq heatmap showing genes positively or negatively associated with increasing sMP burden at nominal *P*-values < 0.05 after adjusting for age and sex in control lungs from young and old donors in the Belgium ageing cohort. Decreased expression is indicated in dark purple and increased expression in bright yellow. Genes are ranked by *P*-value, and expression levels are displayed as gene-wise Z-scores. Gene symbols associated with endothelial/epithelial homeostasis and NK-cell/neutrophilic responses are highlighted on the right. Bulk RNA-seq data quality report is shown in **Figure S2**. **(B)** Median-ratio normalized bulk RNA-seq gene counts and **(C)** qPCR examination of selected genes in young lung samples. Genes were selected based on nominal *P*-values, linear regression coefficients (R²), and geometric mean gene counts.

### Selected genes associated with sMP burden show distinct protein localization patterns in lung tissue with a close COL18A1 relationship

*COL18A1, PDE4B, ARRDC4, TM4SF1, PUS10,* and *DES* were selected for further validation based on their nominal *P*-values, R² coefficients, and geometric mean expression levels (**Figure 4B**). The analysis focused on the young donors because sMP burden was more evenly distributed across samples. qPCR analysis showed expression patterns consistent with those observed by bulk RNA-seq (**Figure 4C**). For IHC analysis, *COL18A1, PDE4B,* and *TM4SF1* were prioritized. COL18A1 protein exhibited a fibrillar staining pattern along the luminal aspect of vascular structures (**Figure 5A,D**)^24,38^, whereas PDE4B staining was observed in cells along the apical surface of airways (**Figure 5B,E**)^39^. TM4SF1 showed intense staining in focal regions characterized by abnormal interstitial thickening and cellular infiltration in one of the eight samples (**Figure 5C,F**)^25,40^. In addition, IHC revealed multiple areas of black particulate matter in regions corresponding to the alveolar and airway interstitium in almost all samples (**Figure 5G–I**). However, the presence of sMP could not be confirmed using the methods employed. IHC quantification of DAB staining showed a decreasing trend of COL18A1 expression with increasing sMP burden (**Figures 5J**, **6A-E**), consistent with the transcriptomic findings found.

**Figure 5.**
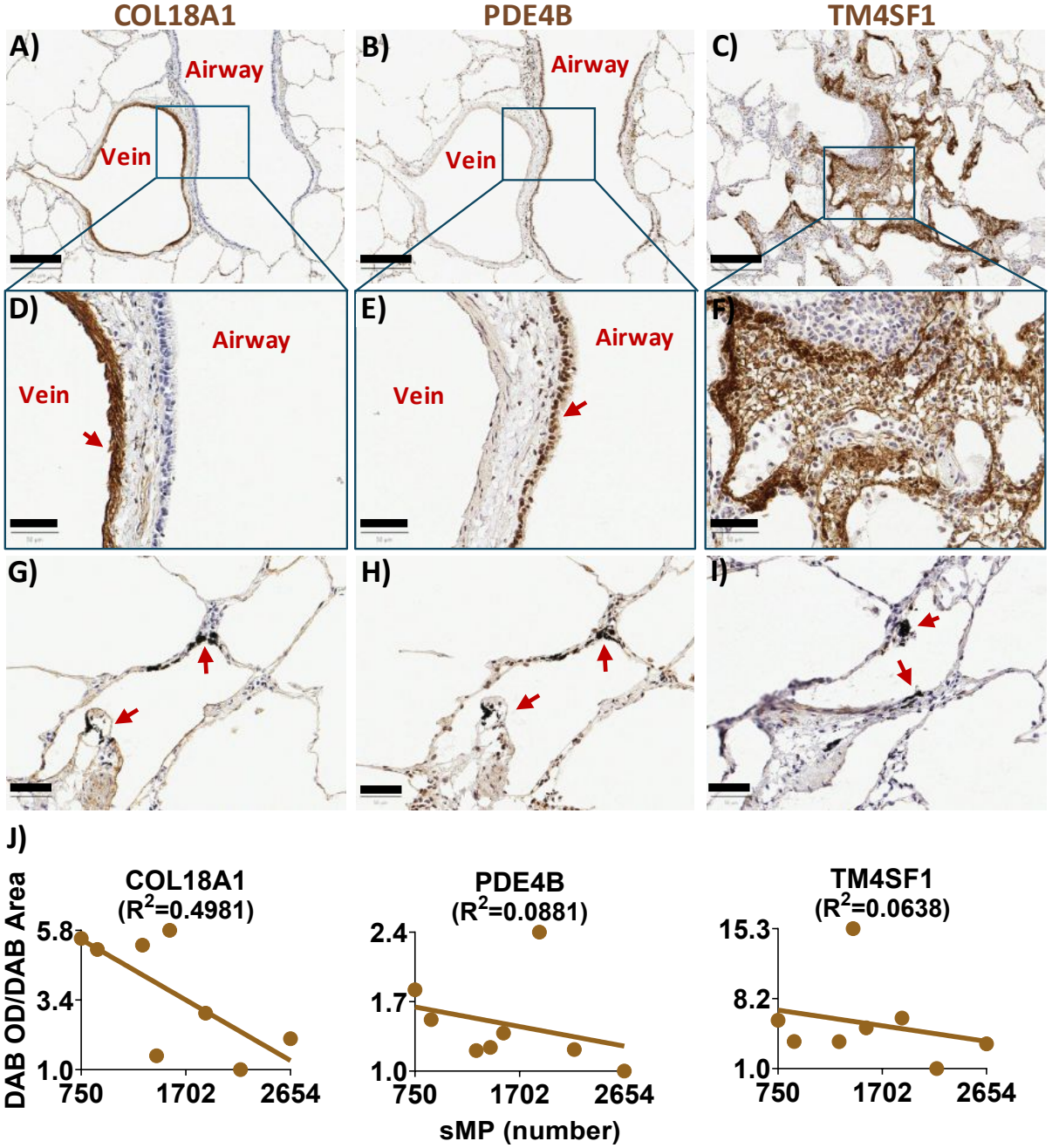
Immunohistochemistry (IHC) localization and quantification of COL18A1, PDE4B, and TM4SF1 in lung tissue. Representative IHC images for (A, D, G) COL18A1, (B, E, H) PDE4B, and (C, F, I) TM4SF1 staining in lung tissue from young controls (n = 8) in Belgium ageing cohort. Positive DAB staining is shown in dark brown, with hematoxylin counterstained in blue. (A, D) COL18A1 staining was prominent in the basement membranes of vascular structures (arrow), whereas (B, E) PDE4B staining was strongly localized to the apical airway epithelium (arrows). (C, F) One sample showed areas of intense TM4SF1 staining in regions consistent with interstitial thickening and cellular infiltration. (G–I) Representative areas containing black particulate matter (arrows), which may represent potential sites of sMP accumulation among other particulate matter. Particulate matter was observed in multiple areas in almost all sections. Scale bars: (A–C) 200 µm; (D–I) 50 µm. (J) Quantification of COL18A1, PDE4B, and TM4SF1 staining, expressed as DAB optical density (OD) normalized to DAB-positive area. Values obtained from negative controls (without primary antibody incubation) were subtracted from those of the corresponding samples. Large airways and large veins as well as images with no or almost no tissue were excluded from the analysis. Results are expressed as fold change, with the lowest value set to 1. DAB staining was isolated by color deconvolution, and the corresponding OD and positive-area values were quantified in ImageJ (Figure S6).

**Figure 6.**
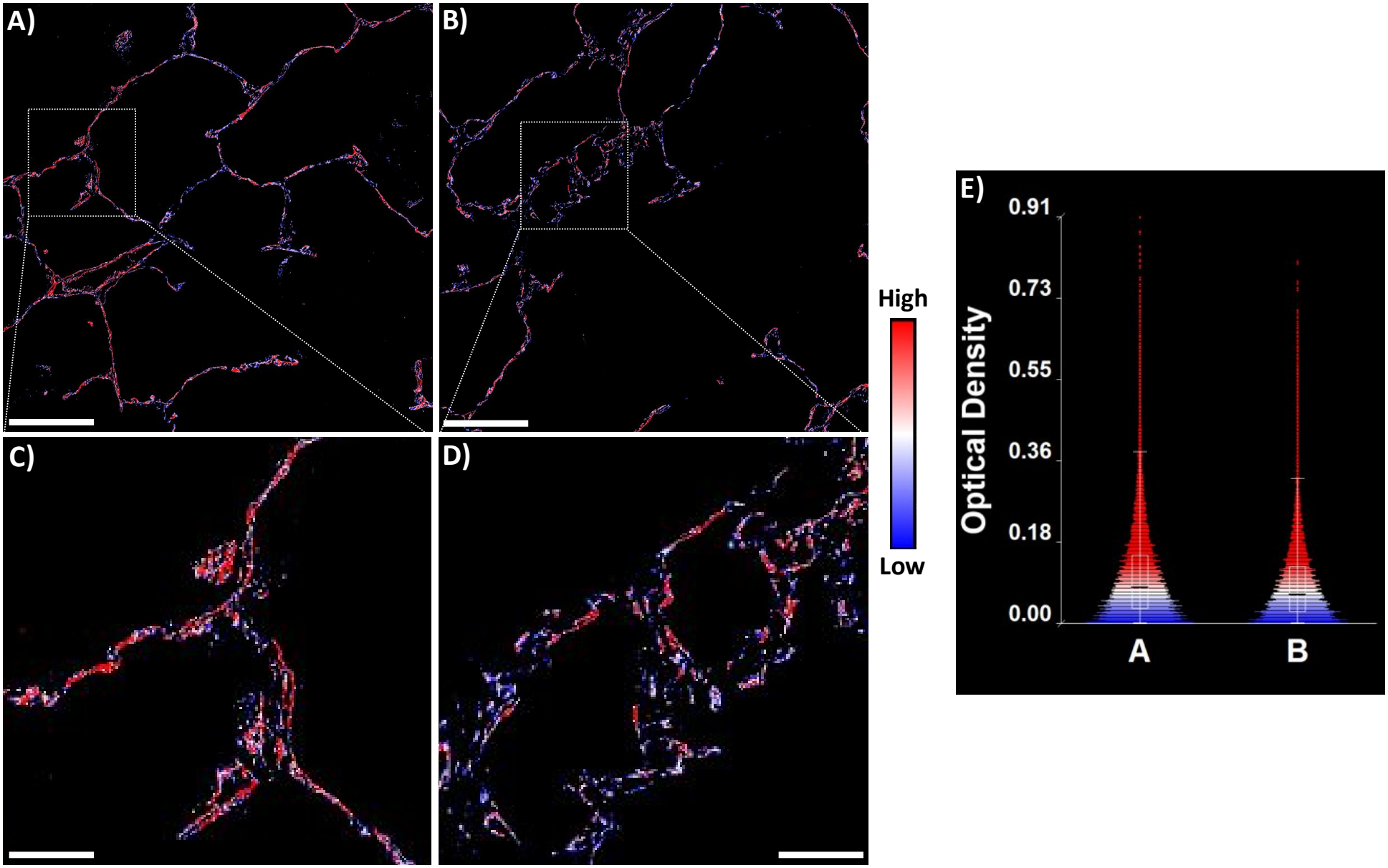
Spatial distribution of COL18A1 DAB staining intensity in lung samples with low and high sMP burden. Representative DAB-deconvoluted IHC images from lung samples with **(A)** low and **(B)** high sMP burden from the young donors in the Belgian ageing cohort, showing the spatial distribution of COL18A1 optical density (OD). **(C, D)** Magnified views of the corresponding images in **(A)** and **(B)**, and **(E)** Violin plots with overlaid box plots with medians and 95 % CI showing the distribution of OD values across pixels in the **(A)** and **(B)** images. A greater proportion of pixels with high OD values (red) is observed in the lung sample with low sMP burden (**A**). One image per sample was selected based on the proximity of its mean OD to the corresponding sample-level mean. The mean OD of the corresponding negative control, processed without primary anti-COL18A1 antibody incubation, was subtracted from each pixel, and negative values were set to zero. Thus, the blue, white, and red pixels represent OD values above the respective negative-control mean. Heatmap contrast was adjusted by mapping the upper 85% of the OD range to pure red, as most OD values were concentrated within the lower 15% of the range. Scale bars: **(A, B)** 100 µm; **(C, D)** 25 µm.

## DISCUSSION

In this study, we investigated the presence, burden, and physicochemical characteristics of sMP in human distal lung tissues following standardize procedures previously implemented for lung tissue^22^. We detected substantial sMP amounts with comparable burdens in non-diseased, IPF, and COPD lungs, and no significant differences between young and aged non-diseased individuals. Nylon, ABS, and chloroprene rubber were identified as the predominant components, with particles exhibiting diverse morphologies and sizes compatible with airborne inhalation, including elongated fibers. Transcriptomic analysis revealed that increasing sMP burdens were associated with gene expression patterns indicative of decreased endothelial and epithelial homeostasis, alongside increased NK/T-cell cytotoxicity and neutrophil-related response. Among individual genes, *COL18A1*, *PDE4B*, and *TM4SF1* showed the strongest associations.

The amounts of sMP detected in our study were substantially higher than those previously reported in lung tissue^7–9,22^. This difference may reflect the implementation of the GlowTech method^1,21^, which facilitates the discrimination of sMP from natural polymers or inorganic particulate matter by exploiting the increased autofluorescence associated with environmentally-induced chemical weathering of synthetic plastics^41^. Previous studies have largely relied on QCL-IR or µFTIR for sMP detection and quantification. Although these techniques enable chemical identification with high specificity and spatial resolution, they are constrained by particle-size detection limits (typically >20-10 µm) and potential spectral mismatches with reference standards arising from complex plastic mixtures and weathering-induced chemical modifications^11^. These limitations may result in an underestimation of sMP abundance. Consistently, recent studies using quantitative pyrolysis–gas chromatography–mass spectrometry (Py-GC/MS) have reported sMP burdens ranging from hundreds to thousands of µg per gram of tissue in human organs^42^, including the lung^43^, suggesting a significant higher burden than those quantified by spectroscopic techniques. Collectively, these findings suggest that the accumulation of sMP in human tissues, including the lung, may be greater than previously appreciated.

We applied QCL-IR to obtain a preliminary compositional fingerprint of the sMP detected by GlowTech. We identified a heterogeneous matching for polymers with diverse industrial and occupational applications, several of which have previously been reported in human lung tissue^7,8,43^. This diversity is consistent with evidence of increasing plastic diversity in the environment and human tissues^8^, potentially reflecting the increasing production and application of plastics over recent decades. Among the polymers identified, nylon, ABS, and chloroprene rubber were the most abundant. Nylon is of particular interest given reports of work-related interstitial lung disease (ILD) among workers at multiple flocking facilities^44^, as well as a recent study identifying polyamide (nylon) as the most abundant sMP in bronchoalveolar lavage fluid (BALF) and blood from patients with ILD^45^. ABS has been reported to induce oxidative stress and affect cell viability in human small airway epithelial cells^46^, while occupational exposure to chloroprene monomer has been associated with respiratory eosinophilia and pulmonary infiltrates in rubber workers^47^. The growing evidence of potentially diverse plastic mixtures in human tissues, including lung, underscores the need to further investigate the biological effects of these less-studied but increasingly found polymers.

Morphological analysis revealed overall smaller particle sizes than those typically reported for sMP in previous human lung studies^7–9,17^, suggesting that perhaps complementary analytical approaches combining GlowTech and SEM imaging may facilitate the detection and characterization of smaller microplastics that could be overlooked by QCL-IR alone. Although PM_2.5_ is defined by aerodynamic rather than physical diameter, the relatively low density and non-spherical geometry of polymer particles may allow sMP with physical diameters greater than 2.5 µm, such as those identified in our study and elsewhere^7–9,17^, to exhibit aerodynamic diameters compatible with deep respiratory deposition^48^. Most sMP exhibited particle-like morphologies with modest elongation, whereas only a small proportion displayed the high aspect ratios characteristic of elongated fibers, consistent with previous studies reporting a predominance of particle-like morphologies^8,17^.

IPF and COPD have been associated with chronic exposure to environmental and occupational pollutants, including cigarette smoke, air pollution, and airborne dust^49,50^. However, relatively few studies have investigated the presence and burden of sMP in patients with ILD^45,51^ and COPD^52,53^, focusing primarily on BALF and blood samples, whereas studies examining lung tissue have mainly focused on lung cancer^22,54^. Although some studies have reported higher sMP burdens in diseased samples, differences have not always been consistently significant, partly because substantial sMP burdens have also been detected in non-diseased samples. Consistent with these observations, our analysis revealed substantial sMP burdens across non-diseased, IPF, and COPD lungs, with no significant differences among groups. Collectively, these findings suggest that sMP are widely present in human lung tissue, while disease-associated differences in their burden may be modest or variable. Nevertheless, experimental and emerging pre-clinical evidence suggests that sMP can exacerbate inflammatory, oxidative, and other disease-relevant responses^13–15^, raising the possibility that their contribution to pulmonary disease may involve the modulation or aggravation of established pathological processes.

Similarly, the analysis of non-diseased lung tissue revealed no significant difference in sMP burden between young and aged individuals. Studies examining age-related differences in other human tissues are scarce and have not reported a positive association between age and sMP burden^55,56^, providing no clear evidence of progressive accumulation over adulthood. The lack of significant differences in sMP burden across disease groups and age ranges may also reflect differences in tissue characteristics. For instance, lung tissue weight was significantly higher in the IPF and aged donors (**Figure S5**), complicating further comparisons across groups.

Despite the growing number of studies investigating environmental sMP burdens in human tissues, analyses of their transcriptomic associations remain scarce^57,58^, with only one previous study reporting associations in adenocarcinoma lung tissue^43^. In our study, increasing sMP burden was associated with progressively lower expression of genes related to endothelial/vascular homeostasis and stromal/epithelial repair, alongside higher expression of genes associated with NK/T-cell cytotoxicity and granulocytic/neutrophilic response in both young and aged non-diseased individuals. These findings are consistent with experimental evidence showing that pre-clinical exposure to artificial sMP can persistently impair endothelial function^59^ and epithelial repair^60^, and promote NK-cell^61^ and neutrophil infiltration^62^ in the lung and other tissues. The predominance of the observed cytotoxic lymphocyte-associated signatures over classical innate inflammatory response may point to the possibility that incomplete phagocytic clearance allows sMP to persist in lung tissue, potentially contributing to endothelial and epithelial dysfunction and promoting subsequent immune-mediated cytotoxic responses.

Among the genes nominally associated with sMP burden, *COL18A1*, *PDE4B*, *ARRDC4*, *TM4SF1*, *PUS10*, and *DES* showed the strongest individual associations in young donors while being expressed at relative high levels. Among these, *COL18A1*, *PDE4B*, and *TM4SF1* are of particular interest given their reported roles in pulmonary vascular biology and tissue remodeling. *COL18A1*, a component of pulmonary endothelial basement membranes, has been implicated in pulmonary vascular development and remodeling^24,38^. Its reduced expression, together with that of several other endothelial- and epithelial-related genes, is consistent with potential alterations in the basement membrane compartment. *PDE4B*, which has been implicated in the regulation of pulmonary vascular permeability and inflammation^29^, also showed one of the strongest associations. This finding is of particular interest given that PDE4B is the molecular target of nerandomilast, a recently approved treatment for IPF^63^. *TM4SF1*, a gene widely studied in cancer biology^64^, marks a distinct endothelial subpopulation with putative progenitor characteristics in distal pulmonary arteries and has been reported to be downregulated in the lungs and endothelial cells of patients with pulmonary arterial hypertension^25^. IHC analysis further revealed prominent COL18A1 staining in vascular structures and PDE4B staining in the airway epithelium^39^. Notably, intense TM4SF1 staining in areas of abnormal interstitial thickening raises the possibility of a role in focal vascular and tissue remodeling events^40,64^. Finally, IHC quantification showed a consistent decreasing pattern for COL18A1, providing additional support for investigating its potential involvement in sMP-associated lung tissue alterations.

This study has some limitations. First, the relatively small sample size may have limited statistical power to detect robust associations with study covariates. Second, comparisons across samples were complicated by differences in lung tissue characteristics arising from heterogeneous disease backgrounds and age ranges, as well as the lack of comprehensive information on patient’s occupational and residential environments, which may have influenced their exposure. Third, currently available techniques offer limited capacity to spatially resolve and characterize sMPs within histological sections limiting the detection of locally enriched biological responses.

We sought to mitigate these limitations by analyzing cohorts independently to minimize potential batch-related differences, processing comparable tissue volumes, and using absolute sMP counts to account for differences in tissue density and weight across disease and age groups. We also adjusted for relevant covariates when assessing transcriptomic associations. Given the limitations to spatially resolve sMP within tissue sections, we focused on bulk transcriptomic associations. Consequently, the observed results may reflect diluted molecular signals and should be interpreted as exploratory rather than definitive evidence. Finally, non-diseased and younger samples were prioritized for qPCR and IHC examination to reduce biological variability associated with disease status and age.

## CONCLUSIONS

This study suggests that a substantial burden of sMP is present in human distal lung tissues, with no statistically significant differences observed across disease groups or age ranges. The detected sMP exhibited diverse physicochemical compositions, potentially reflecting the increasing production and diversification of plastic contamination over recent decades, and encompassed particle sizes compatible with aerosol generation and deposition in the distal airways. Exploratory transcriptomic associations suggested alterations in endothelial and epithelial homeostasis, alongside increased NK/T-cell cytotoxicity and neutrophilic-associated responses with increasing sMP burden. Future studies should aim to spatially resolve the physicochemical properties of sMP in histological sections, enabling the characterization of locally enriched biological responses, ultimately providing further insight into the implications of sMP in pulmonary pathophysiology.

## Author contributions

JMM, DM, DDD and NK conceptualized and designed the study. DD digested lung samples and detected, quantified and characterized microplastics. JMM and GD processed lung samples and managed shipments. JMM and NK performed clinical, transcriptomic and immunohistochemistry analysis. GD and NK gathered and provided US cohort samples. MZO, VG, CH, PK, RV, SE, LJC, WAW and BMV gathered and provided Belgium cohort samples and associated clinical data. JMM, AP, DM, DDD and NK secured funding for the study. JMM analyzed the results, prepared figures and wrote the manuscript. DM, DDD and NK revised results and edited the manuscript. All authors revised the manuscript. JMM, DM, DDD and NK are the guarantors of the manuscript.

## Acknowledgments

The authors acknowledge the Yale Center for Genome Analysis, which is supported by the NIH National Institute of General Medical Sciences (award number 1S10OD030363-01A1) for bulk RNA-seq library preparation and sequencing, the Yale Pathology Tissue Services for tissue paraffin embedding and sectioning, and the Yale Advanced Diagnostics Tests Laboratory for slide scanner imaging.

## Data availability

All data, processing and workflow analysis associated with this manuscript can be accessed for reuse and reproducibility for research purposes from Zenodo (https://doi.org/10.5281/zenodo.24952479), RNA-seq data generated are available from NCBI Gene Expression Omnibus <u>GSE354333</u>, as long as there is proper acknowledgement of the manuscript. For commercial purposes, please contact JMM, DM, DDD and NK.

## REFERENCES

1. Deheyn DD, Jeuris I, Dougherty A. Analysis of small microparticles from snow in Park City, Utah (USA): How much of it is plastic? Micropl&Nanopl. 2026;6(1):53. doi:10.1186/s43591-026-00206-4

2. Jiang W, Yan X, Lv Y. A critical review on the migration, transformation, sampling, analysis and environmental effects of microplastics in the environment. Journal of Environmental Sciences. 2025;154:645–664. doi:10.1016/j.jes.2024.05.018

3. Zhu Y, Che R, Zong X, et al. A comprehensive review on the source, ingestion route, attachment and toxicity of microplastics/nanoplastics in human systems. Journal of Environmental Management. 2024;352:120039. doi:10.1016/j.jenvman.2024.120039

4. Luo D, Chu X, Wu Y, et al. Micro- and nano-plastics in the atmosphere: A review of occurrence, properties and human health risks. Journal of Hazardous Materials. 2024;465:133412. doi:10.1016/j.jhazmat.2023.133412

5. Gou Z, Wu H, Li S, Liu Z, Zhang Y. Airborne micro- and nanoplastics: emerging causes of respiratory diseases. Part Fibre Toxicol. 2024;21(1):50. doi:10.1186/s12989-024-00613-6

6. Triantafyllaki M, Chalvatzaki E, Torres-Agullo A, et al. The fate of airborne microfibers in the human respiratory tract in different microenvironments. Science of The Total Environment. 2024;953:176000. doi:10.1016/j.scitotenv.2024.176000

7. Jenner LC, Rotchell JM, Bennett RT, Cowen M, Tentzeris V, Sadofsky LR. Detection of microplastics in human lung tissue using μFTIR spectroscopy. Science of The Total Environment. 2022;831:154907. doi:10.1016/j.scitotenv.2022.154907

8. Marfella R, Prattichizzo F, La Grotta R, et al. Microplastics in human lung tissue from autopsy samples collected in 1991 and 2024: a comparative post-mortem study. Lancet Reg Health Eur. 2026;69:101804. doi:10.1016/j.lanepe.2026.101804

9. Zhu L, Kang Y, Ma M, et al. Tissue accumulation of microplastics and potential health risks in human. Science of The Total Environment. 2024;915:170004. doi:10.1016/j.scitotenv.2024.170004

10. Sucharitakul P. Replicating real-world microplastics with accelerated physicochemical ageing. Nat Rev Earth Environ. 2024;5(5):334–334. doi:10.1038/s43017-024-00550-0

11. Kozloski R, Cowger W, Arienzo MM. Moving toward automated µFTIR spectra matching for microplastic identification: addressing false identifications and improving accuracy. Micropl&Nanopl. 2024;4(1):27. doi:10.1186/s43591-024-00106-5

12. Faltynkova A, Johnsen G, Wagner M. Hyperspectral imaging as an emerging tool to analyze microplastics: A systematic review and recommendations for future development. Micropl&Nanopl. 2021;1(1):13. doi:10.1186/s43591-021-00014-y

13. Muhammad AR, Aditya MR, Lestari B, Sulistomo HW. Sub-acute polyethylene microplastic inhalation exposure induced pulmonary toxicity in wistar rats through inflammation and oxidative stress. Toxicology Reports. 2025;14:102067. doi:10.1016/j.toxrep.2025.102067

14. Li Y, Shi T, Li X, et al. Inhaled tire-wear microplastic particles induced pulmonary fibrotic injury via epithelial cytoskeleton rearrangement. Environment International. 2022;164:107257. doi:10.1016/j.envint.2022.107257

15. Yang S, Zhang T, Ge Y, Yin L, Pu Y, Liang G. Inhalation exposure to polystyrene nanoplastics induces chronic obstructive pulmonary disease-like lung injury in mice through multi-dimensional assessment. Environmental Pollution. 2024;347:123633. doi:10.1016/j.envpol.2024.123633

16. Xiang Y, Bai CL, Ma L, Liu LY, Zhang ZF, Guo Y. Evidence of microplastics in human lung tissue: Relationship with clinical indicators. Journal of Environmental Sciences. Published online May 8, 2026. doi:10.1016/j.jes.2026.05.016

17. Wang S, Lu W, Cao Q, et al. Microplastics in the Lung Tissues Associated with Blood Test Index. Toxics. 2023;11(9):759. doi:10.3390/toxics11090759

18. Zhao AY, Unterman A, Abu Hussein NS, et al. Single-Cell Analysis Reveals Novel Immune Perturbations in Fibrotic Hypersensitivity Pneumonitis. Am J Respir Crit Care Med. 210(10):1252–1266. doi:10.1164/rccm.202401-0078OC

19. De Man R, McDonough JE, Adams TS, et al. Single-cell atlas of human lung aging identifies cell type dyssynchrony and increased transcriptional entropy. Nat Commun. 2026;17:2095. doi:10.1038/s41467-026-68810-9

20. Beeckmans H, Kerckhof P, Geudens V, et al. A Transcriptomic Atlas of Chronic Lung Allograft Dysfunction. Eur Respir J. Published online July 23, 2026:2502380. doi:10.1183/13993003.02380-2025

21. Deheyn DD, Ayesu J, Skinner B. Small microplastics and microfibers found in high concentrations around Kantamanto, the world’s largest secondhand textile market in Accra, Ghana: A citizen science study. Environmental Advances. 2026;24:100711. doi:10.1016/j.envadv.2026.100711

22. Gholami M, Vaezi A, Firouzi A, et al. Microplastic accumulation in the human lung: distinct signatures in lung cancer vs normal tissue. Am J Respir Crit Care Med. 2026;212(6):1166–1169. doi:10.1093/ajrccm/aamag081

23. Schupp JC, Adams TS, Cosme C, et al. Integrated Single-Cell Atlas of Endothelial Cells of the Human Lung. Circulation. 2021;144(4):286–302. doi:10.1161/CIRCULATIONAHA.120.052318

24. Ambade AS, Naranjo M, Tuhy T, et al. Collagen 18A1/Endostatin Expression in the Progression of Right Ventricular Remodeling and Dysfunction in Pulmonary Arterial Hypertension. Am J Respir Cell Mol Biol. 71(3):343–355. doi:10.1165/rcmb.2024-0039OC

25. Hong J, Wong B, Huynh C, et al. Tm4sf1-marked Endothelial Subpopulation Is Dysregulated in Pulmonary Arterial Hypertension. Am J Respir Cell Mol Biol. 2023;68(4):381–394. doi:10.1165/rcmb.2022-0020OC

26. Vanegas-Avendano ND, Chen H, Wellmerling J, et al. Transcriptional and spatial profiling of fibroblasts from human lungs highlights CTHRC1+ cells as fibrogenic signaling hubs in fibrosis. bioRxiv. Published online April 10, 2026:2026.04.08.717092. doi:10.64898/2026.04.08.717092

27. Ng-Blichfeldt JP, de Jong T, Kortekaas RK, et al. TGF-β activation impairs fibroblast ability to support adult lung epithelial progenitor cell organoid formation. American Journal of Physiology-Lung Cellular and Molecular Physiology. 2019;317(1):L14–L28. doi:10.1152/ajplung.00400.2018

28. Nordgren TM, Heires AJ, Bailey KL, et al. Docosahexaenoic acid enhances amphiregulin-mediated bronchial epithelial cell repair processes following organic dust exposure. American Journal of Physiology-Lung Cellular and Molecular Physiology. 2018;314(3):L421–L431. doi:10.1152/ajplung.00273.2017

29. Ma H, Shi J, Wang C, et al. Blockade of PDE4B limits lung vascular permeability and lung inflammation in LPS-induced acute lung injury. Biochem Biophys Res Commun. 2014;450(4):1560–1567. doi:10.1016/j.bbrc.2014.07.024

30. Li Y, Wang Z, Wang J, et al. ARRDC4-mediated glycolysis enhances innate immunity to influenza A virus through fructose-1,6-bisphosphate. Proceedings of the National Academy of Sciences. 2025;122(35):e2512385122. doi:10.1073/pnas.2512385122

31. Madej M, Ngoc PCT, Muthukumar S, et al. PUS10-induced tRNA fragmentation impacts retrotransposon-driven inflammation. Cell Reports. 2025;44(6). doi:10.1016/j.celrep.2025.115735

32. Rebuffet L, Melsen JE, Escalière B, et al. High-dimensional single-cell analysis of human natural killer cell heterogeneity. Nat Immunol. 2024;25(8):1474–1488. doi:10.1038/s41590-024-01883-0

33. Mola S, Foisy S, Boucher G, et al. A transcriptome-based approach to identify functional modules within and across primary human immune cells. PLoS One. 2020;15(5):e0233543. doi:10.1371/journal.pone.0233543

34. Hoogendijk AJ, Pourfarzad F, Aarts CEM, et al. Dynamic Transcriptome-Proteome Correlation Networks Reveal Human Myeloid Differentiation and Neutrophil-Specific Programming. Cell Reports. 2019;29(8):2505–2519.e4. doi:10.1016/j.celrep.2019.10.082

35. Sunata K, Miyata J, Kawashima Y, et al. Inflammatory profile of eosinophils in asthma-COPD overlap and eosinophilic COPD: a multi-omics study. Front Immunol. 2024;15. doi:10.3389/fimmu.2024.1445769

36. Biasin V, Crnkovic S, Sahu-Osen A, et al. PDGFRα and αSMA mark two distinct mesenchymal cell populations involved in parenchymal and vascular remodeling in pulmonary fibrosis. American Journal of Physiology-Lung Cellular and Molecular Physiology. 2020;318(4):L684–L697. doi:10.1152/ajplung.00128.2019

37. Choo YY, Sakai T, Komatsu S, et al. Calponin 1 contributes to myofibroblast differentiation of human pleural mesothelial cells. American Journal of Physiology-Lung Cellular and Molecular Physiology. 2022;322(3):L348–L364. doi:10.1152/ajplung.00289.2021

38. Hoffmann J, Marsh LM, Pieper M, et al. Compartment-specific expression of collagens and their processing enzymes in intrapulmonary arteries of IPAH patients. American Journal of Physiology-Lung Cellular and Molecular Physiology. 2015;308(10):L1002–L1013. doi:10.1152/ajplung.00383.2014

39. Susuki-Miyata S, Miyata M, Lee BC, et al. Cross-talk between PKA-Cβ and p65 mediates synergistic induction of PDE4B by roflumilast and NTHi. Proc Natl Acad Sci U S A. 2015;112(14):E1800–E1809. doi:10.1073/pnas.1418716112

40. Cober ND, McCourt E, Godoy RS, et al. Mapping disease-specific vascular cell populations responsible for obliterative arterial remodelling during the development of pulmonary arterial hypertension. Cardiovasc Res. 2025;121(13):2095–2112. doi:10.1093/cvr/cvaf146

41. Wang C, Gu X, Dong R, et al. Natural Solar Irradiation Produces Fluorescent and Biodegradable Nanoplastics. Environ Sci Technol. 2023;57(16):6626–6635. doi:10.1021/acs.est.2c07537

42. Stenzel MH. The dark matter in water, air and land: from microplastic to invisible nanoplastics. Mater Horiz. 2026;13(4):1628–1648. doi:10.1039/d5mh01544h

43. Liu R, Guo X, Yang G, et al. Formation of metal-microplastic complexes in lung adenocarcinoma is associated with increased risk of cancer progression. J Hazard Mater. 2025;494:138517. doi:10.1016/j.jhazmat.2025.138517

44. Turcotte SE, Chee A, Walsh R, et al. Flock worker’s lung disease: natural history of cases and exposed workers in Kingston, Ontario. Chest. 2013;143(6):1642–1648. doi:10.1378/chest.12-0920

45. Özgen Alpaydin A, Uçan ES, Köktürk M, et al. Microplastics, as a risk factor in the development of interstitial lung disease-a preliminary study. Environmental Pollution. 2024;363:125054. doi:10.1016/j.envpol.2024.125054

46. Farcas MT, Stefaniak AB, Knepp AK, et al. Acrylonitrile butadiene styrene (ABS) and polycarbonate (PC) filaments three-dimensional (3-D) printer emissions-induced cell toxicity. Toxicol Lett. 2019;317:1–12. doi:10.1016/j.toxlet.2019.09.013

47. Bascom R, Fisher JF, Thomas RJ, Yang WN, Baser ME, Baker JH. Eosinophilia, respiratory symptoms and pulmonary infiltrates in rubber workers. Chest. 1988;93(1):154–158. doi:10.1378/chest.93.1.154

48. Jachak AC, Pagone F. Particle deposition in the human lung as a function of microplastics’ shape, size, orientation, and type. jeea. 2026;5(1):N/A-N/A. doi:10.20517/jeea.2025.45

49. Gandhi SA, Min B, Fazio JC, et al. The Impact of Occupational Exposures on the Risk of Idiopathic Pulmonary Fibrosis: A Systematic Review and Meta-Analysis. Ann Am Thorac Soc. 2024;21(3):486–498. doi:10.1513/AnnalsATS.202305-402OC

50. Wang T, Liang M, Ye X, et al. Ambient air pollution exposure, mediating biomarkers and risk of COPD: a cohort study and meta-analysis. European Respiratory Review. 2025;34(177). doi:10.1183/16000617.0055-2025

51. Tokito T, Kido T, Nagafuchi O, et al. Microplastics in Human Bronchoalveolar Lavage Fluid. Respirology. 2025;30(12):1141–1152. doi:10.1111/resp.70107

52. Helgeson SA, Alaws H, Ibrahim MI, Lee AS, Vlecken DHW, Baig HZ. The Association of Microplastics in Peripheral Blood and Pulmonary Disease: A Pilot Study. J Xenobiot. 2026;16(3):72. doi:10.3390/jox16030072

53. Wei YY, Chen TT, Zhang DW, et al. Microplastics exacerbate ferroptosis via mitochondrial reactive oxygen species-mediated autophagy in chronic obstructive pulmonary disease. Autophagy. 2025;21(8):1717–1743. doi:10.1080/15548627.2025.2481126

54. Dimeas IE, Zakynthinos GE, Salmas C, et al. Microplastics in Human Thoracic Tissues: Increased Burden in Patients with Lung Malignancy. J Clin Med. 2026;15(17):6503. doi:10.3390/jcm15176503

55. Nihart AJ, Garcia MA, El Hayek E, et al. Bioaccumulation of microplastics in decedent human brains. Nat Med. 2025;31(4):1114–1119. doi:10.1038/s41591-024-03453-1

56. Yang Q, Peng Y, Wu X, et al. Microplastics in human skeletal tissues: Presence, distribution and health implications. Environment International. 2025;196:109316. doi:10.1016/j.envint.2025.109316

57. Chen L, Li J, Wu Y, et al. Characterization of Microplastics in Human Gastric Cancer and Control Tissues and Analysis of Associated Genetic Features. Advanced Healthcare Materials. 2026;15(10):e04291. doi:10.1002/adhm.202504291

58. Chen H, Wang H, Wu F, Zhao Y, Wang X, Zhu Y. Multi-omics integration reveals human placental molecular signatures associated with microplastics exposure. Part Fibre Toxicol. Published online August 29, 2026. doi:10.1186/s12989-026-00697-2

59. Zhang M, Shi J, Huang Q, et al. Multi-omics analysis reveals size-dependent toxicity and vascular endothelial cell injury induced by microplastic exposure in vivo and in vitro. Environ Sci: Nano. 2022;9(2):663–683. doi:10.1039/d1en01067k

60. Song S, van Dijk F, Vasse GF, et al. Inhalable Textile Microplastic Fibers Impair Airway Epithelial Differentiation. Am J Respir Crit Care Med. 2024;209(4):427–443. doi:10.1164/rccm.202211-2099OC

61. Zhao L, Shi W, Hu F, Song X, Cheng Z, Zhou J. Prolonged oral ingestion of microplastics induced inflammation in the liver tissues of C57BL/6J mice through polarization of macrophages and increased infiltration of natural killer cells. Ecotoxicology and Environmental Safety. 2021;227:112882. doi:10.1016/j.ecoenv.2021.112882

62. Tomonaga T, Higashi H, Izumi H, et al. Investigation of pulmonary inflammatory responses following intratracheal instillation of and inhalation exposure to polypropylene microplastics. Part Fibre Toxicol. 2024;21(1):29. doi:10.1186/s12989-024-00592-8

63. Richeldi L, Azuma A, Cottin V, et al. Nerandomilast in Patients with Idiopathic Pulmonary Fibrosis. New England Journal of Medicine. 2025;392(22):2193–2202. doi:10.1056/NEJMoa2414108

64. Shih SC, Zukauskas A, Li D, et al. The L6 Protein TM4SF1 Is Critical for Endothelial Cell Function and Tumor Angiogenesis. Cancer Res. 2009;69(8):3272–3277. doi:10.1158/0008-5472.CAN-08-4886

