## Supplementary figures and methods for "Small Microplastics in the Human Distal Lung: Burden, Physicochemical Characteristics, and Exploratory Transcriptomic Associations"

**Table S1.** Demographic and clinical characteristics of the study participants.

| **US Disease Cohort** | | | | | | | |
|---|---|---|---|---|---|---|---|
| | **Race** | **Age** (years)[a] | **Sex** (Female/Male) | **Smoking** (Former/Never) | **BMI**[a] | **FEV1** (%)[a] | **FVC** (%)[a] |
| **Control** | Caucasian | 70.6±8.4 | ¼ | 0/5 | 28.7±4.4 | 111.8±10.4 | 104.4±11.6 |
| **IPF** | Caucasian | 66.6±3.4 | ¼ | 2/3 | 33.9±6.4 | 82.0±8.0 | 75.6±10.2 |
| *P* value | NA | 0.8095[b] | >0.9999[c] | 0.4444[c] | 0.2111[d] | 0.0019[d] | 0.0059[d] |

BMI, body mass index; FEV1, forced expiratory volume in 1 second; FVC, forced vital capacity; [a]Mean±SD; [b]Mann-Whitney U test; [c]Fisher's exact test; [d]Unpaired t-test.

| **Belgium Disease Cohort** | | | | | | |
|---|---|---|---|---|---|---|
| | **Race** | **Age** (years)[a] | **Sex** (Female/Male) | **Smoking** (Former/Never) | **BMI**[a] | **Collection Year**[a] |
| **Control** | Unknown | 60.6±18.0 | 3/7 | 6/4 | 25.4±3.7 | 2024.2±0.3 |
| **IPF** | Unknown | 61.0±4.4 | 2/8 | 8/2 | 27.9±4.0 | 2023.8±0.4 |
| **COPD** | Unknown | 60.6±3.8 | 4/6 | 10/0 | 23.9±4.1 | 2023.6±0.5 |
| *P* value | NA | 0.9960[b] | 0.6211[c] | 0.0821[c] | 0.1063[e] | 0.0146[d] |

BMI, body mass index; [a]Mean±SD; [b]Brown-Forsythe ANOVA; [c]Chi-square; [d]Kruskal-Wallis; [e]One-way ANOVA.

| **Belgium Aging Cohort** | | | | | | |
|---|---|---|---|---|---|---|
| | **Race** | **Age** (Years)[a] | **Sex** (Female/Male) | **Smoker** (Yes/Never) | **BMI**[a] | **Collection Year**[a] |
| **Young**[d] | Unknown | 34.1±6.9 | 2/6 | 2/6 | 23.5±2.7 | 2017.4±3.4 |
| **Old**[d] | Unknown | 76.3±5.7 | 2/6 | 1/7 | 26.0±4.0 | 2020.3±3.0 |
| *P* value | NA | <0.0001[b] | >0.9999[c] | >0.9999[c] | 0.1875[b] | 0.1162[b] |

BMI, body mass index; [a]Mean±SD; [b]Unpaired t-test; [c]Fisher's exact test; [d]Controls.

For Review Only

Review Only

#### A) US Disease cohort

**Unadjusted associations**

| | sMP | Disease | Sample weight | Age | Sex | Smokerever |
|---|---|---|---|---|---|---|
| **sMP** | | 1.000 | 0.603 | 0.579 | 0.361 | 0.361 |
| **Disease** | 1.000 | | 0.835 | 0.829 | 1.000 | 0.444 |
| **Sample weight** | 0.603 | 0.835 | | 0.918 | 0.361 | 0.361 |
| **Age** | 0.579 | 0.829 | 0.918 | | 0.686 | 0.893 |
| **Sex** | 0.361 | 1.000 | 0.361 | 0.686 | | 1.000 |
| **Smokerever** | 0.361 | 0.444 | 0.361 | 0.893 | 1.000 | |

**Adjusted for the other covariates**

| | sMP | Sex | Age | Sample weight | Disease | Smokerever |
|---|---|---|---|---|---|---|
| **sMP** | | 0.989 | 0.929 | 0.581 | 0.571 | 0.387 |
| **Sex** | 0.989 | | 0.604 | 0.300 | NE | NE |
| **Age** | 0.929 | 0.604 | | 0.230 | 0.415 | 0.512 |
| **Sample weight** | 0.581 | 0.300 | 0.230 | | 0.336 | 0.118 |
| **Disease** | 0.571 | NE | 0.415 | 0.336 | | NE |
| **Smokerever** | 0.387 | NE | 0.512 | 0.118 | NE | |

NE, not estimable due to insufficient data or model separation/non-convergence.

**Pvalue**
0
0.025
0.05
0.5
1

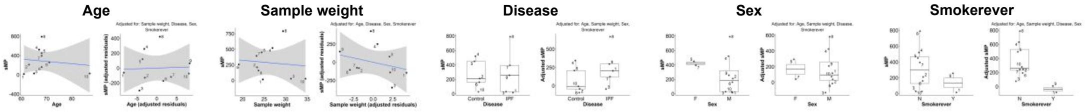


#### B) Belgium Disease cohort

**Unadjusted associations**

| | sMP | Age | Sex | Registration year | Disease | Smoking | Sample weight |
|---|---|---|---|---|---|---|---|
| **sMP** | | 0.913 | 0.213 | 0.151 | 0.096 | 0.036 | 0.021 |
| **Age** | 0.913 | | 0.134 | 0.551 | 0.919 | 0.048 | 0.862 |
| **Sex** | 0.213 | 0.134 | | 0.928 | 0.881 | 0.049 | 0.483 |
| **Registration year** | 0.151 | 0.551 | 0.928 | | 0.015 | 0.348 | 0.256 |
| **Disease** | 0.096 | 0.919 | 0.881 | 0.015 | | 0.123 | 0.001 |
| **Smoking** | 0.036 | 0.048 | 0.049 | 0.348 | 0.123 | | 0.406 |
| **Sample weight** | 0.021 | 0.862 | 0.483 | 0.256 | 0.001 | 0.406 | |

**Adjusted for the other covariates**

| | sMP | Registration year | Age | Smoking | Disease | Sex | Sample weight |
|---|---|---|---|---|---|---|---|
| **sMP** | | 0.939 | 0.436 | 0.391 | 0.300 | 0.034 | 3.9E-04 |
| **Registration year** | 0.939 | | 0.846 | 0.637 | 0.047 | 0.766 | 0.758 |
| **Age** | 0.436 | 0.846 | | 0.436 | 0.965 | 0.184 | 0.614 |
| **Smoking** | 0.391 | 0.637 | 0.436 | | NS | 0.002 | 0.071 |
| **Disease** | 0.300 | 0.047 | 0.965 | NS | | 0.019 | 0.001 |
| **Sex** | 0.034 | 0.766 | 0.184 | 0.002 | 0.019 | | 0.012 |
| **Sample weight** | 3.9E-04 | 0.758 | 0.614 | 0.071 | 0.001 | 0.012 | |

NE, not estimable due to insufficient data or model separation/non-convergence.

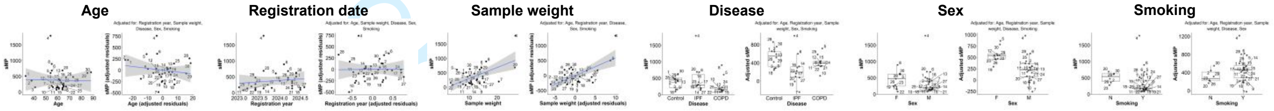


#### C) Belgium Aging cohort

**Unadjusted associations**

| | sMP | Sample weight | Sex | Registration date | Smoking | Age |
|---|---|---|---|---|---|---|
| **sMP** | | 0.996 | 0.952 | 0.700 | 0.590 | 0.448 |
| **Sample weight** | 0.996 | | 0.952 | 0.862 | 0.893 | 0.007 |
| **Sex** | 0.952 | 0.952 | | 0.504 | 1.000 | 0.430 |
| **Registration date** | 0.700 | 0.862 | 0.504 | | 0.686 | 0.251 |
| **Smoking** | 0.590 | 0.893 | 1.000 | 0.686 | | 0.381 |
| **Age** | 0.448 | 0.007 | 0.430 | 0.251 | 0.381 | |

**Adjusted for the other covariates**

| | sMP | Sex | Registration date | Smoking | Age | Sample weight |
|---|---|---|---|---|---|---|
| **sMP** | | 0.798 | 0.610 | 0.385 | 0.136 | 0.049 |
| **Sex** | 0.798 | | 0.975 | 0.213 | 0.356 | 0.338 |
| **Registration date** | 0.610 | 0.975 | | 0.420 | 0.125 | 0.216 |
| **Smoking** | 0.385 | 0.213 | 0.420 | | 0.038 | 0.016 |
| **Age** | 0.136 | 0.356 | 0.125 | 0.038 | | 0.005 |
| **Sample weight** | 0.049 | 0.338 | 0.216 | 0.016 | 0.005 | |

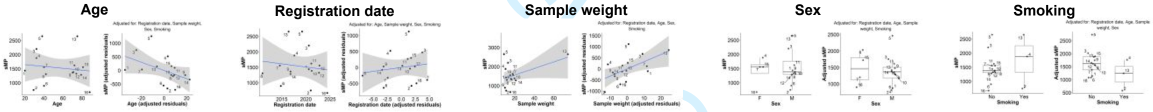


**Figure S1. Associations between sMP and study covariates.** Tables show *P*-values, and plots show individual sample values for **A)** US Disease, **B)** Belgium Disease, and **C)** Belgium Aging cohorts, before and after adjustment for the other covariates. Spearman correlation, Mann–Whitney U or Kruskal–Wallis tests, and Fisher’s exact or chi-square tests were used for numeric–numeric, numeric–categorical, and categorical–categorical pairwise comparisons, respectively. Adjusted *P*-values were obtained from multivariable regression models including all other available covariates. Adjusted plots were generated using residuals from models of sMP and the corresponding continuous covariate, or, for categorical covariates, by combining estimated marginal means with model residuals. Adjusted values should be interpreted cautiously given the small sample size and potential covariate imbalance in some cases.

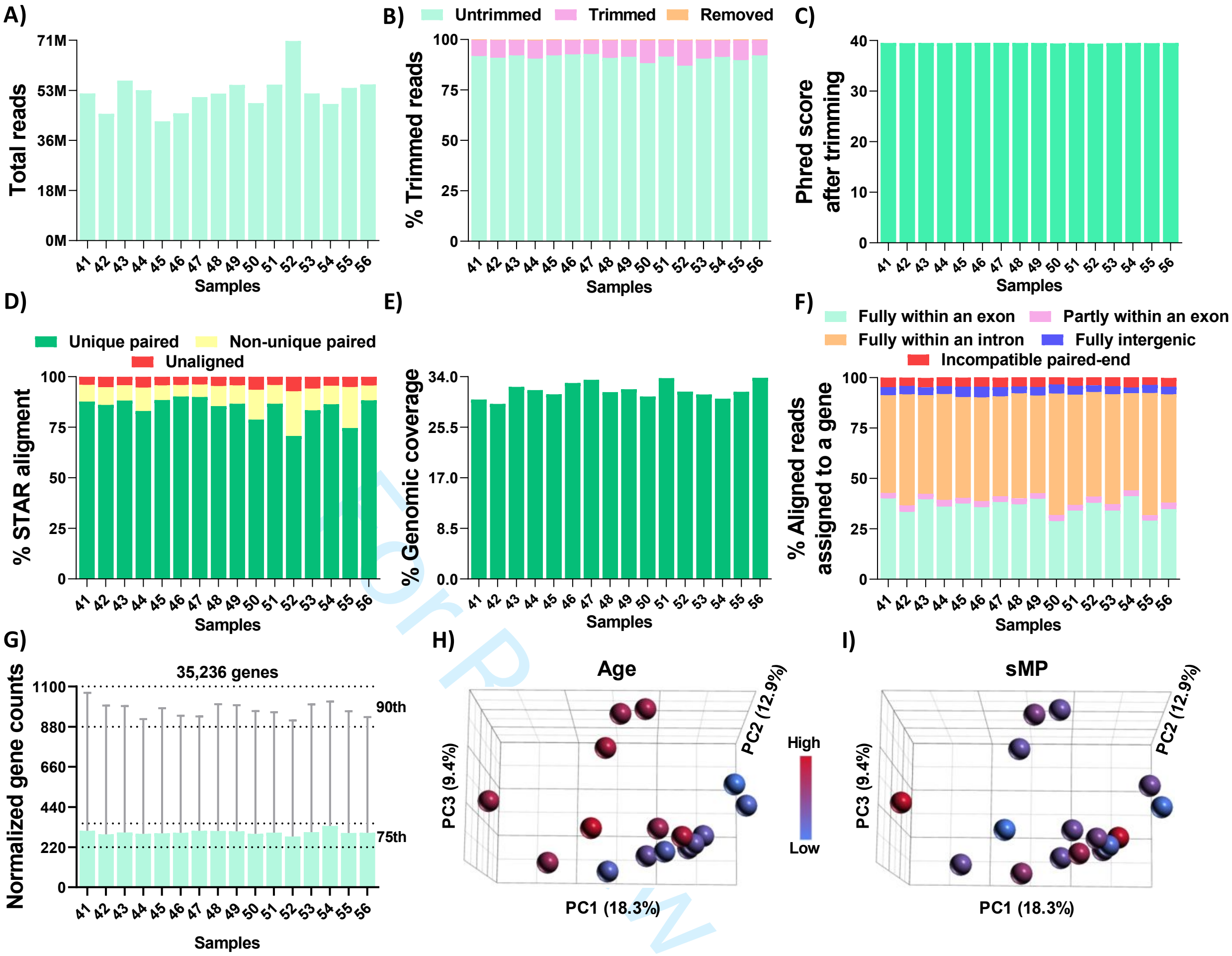


**Figure S2. Bulk RNA-seq data quality report of the Belgium aging cohort samples. A)** Total reads per sample. **B)** Reads retained and removed during trimming. **C)** Phred quality scores after trimming (Q40 corresponds to a base-calling error probability of 0.01 %, or 99.99 % base-call accuracy). **D)** Alignment of reads to the human reference genome (hg38) using STAR v2.7.8a. **E)** Genomic coverage following read alignment. **F)** Assignment of reads to annotated genes using the Partek E/M Ensembl release 115 transcript annotation model. **G)** Distribution of DESeq2 median-ratio-normalized gene counts across samples, a total of 35,236 genes were quantified across all samples. The 90th and 75th percentiles indicate the gene-count values at or below which 90% and 75% of genes fall. **H)** Principal component analysis (PCA) supporting the ability of the bulk RNA-seq data to capture age-associated differences. **I)** No clear separation according to sMP burden suggests a modest contribution to the overall sample variation. In **H, I)** red indicates higher age or sMP burden, whereas blue indicates lower age or sMP burden, respectively.

For Review Only

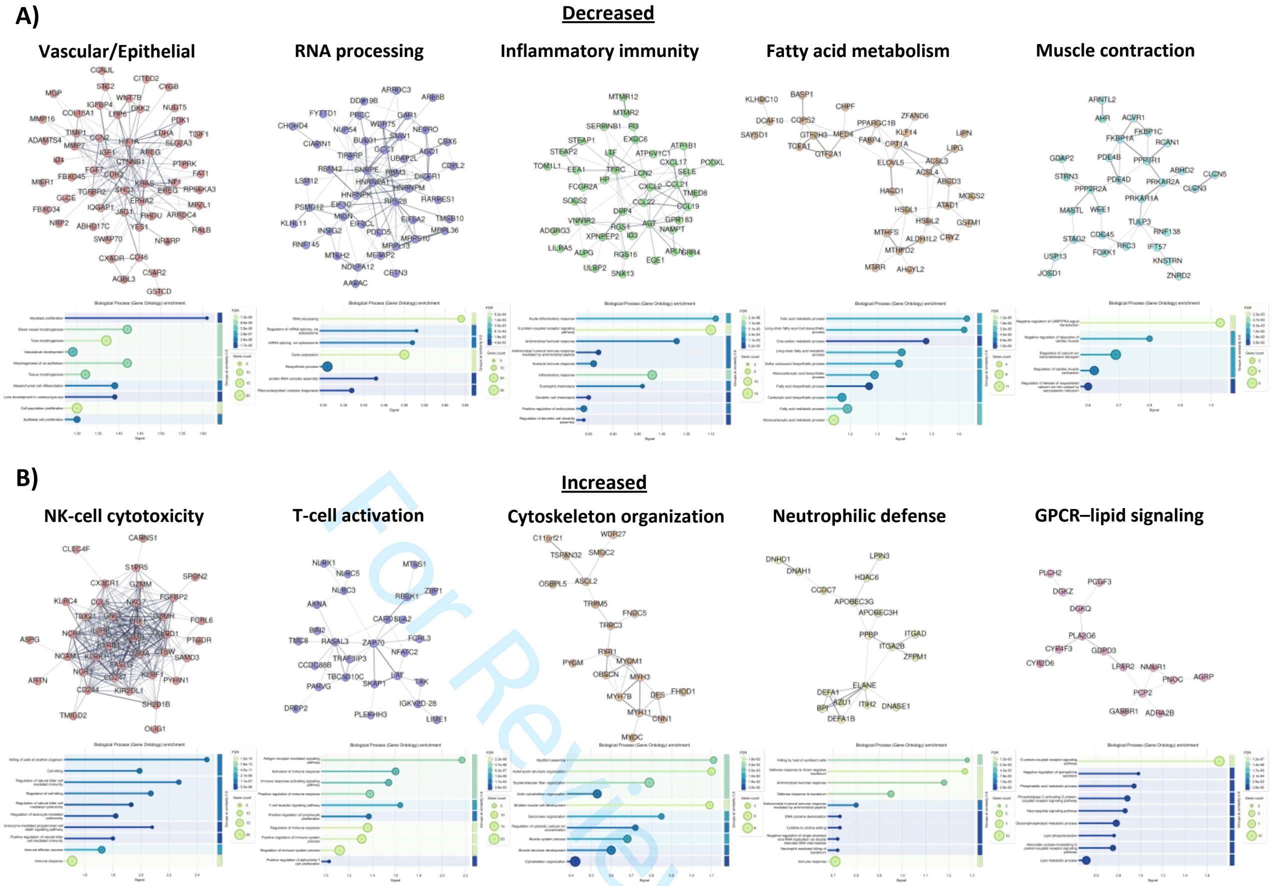


**Figure S3. Functional enriched clusters associated with sMP burden.** Most relevant protein–protein interaction (PPI) network clusters associated with **A)** decreased and **B)** increased GO biological processes in relation to increasing sMP burden, ordered by the number of proteins in each cluster (from highest to lowest). Bulk RNA-seq genes meeting the nominal significance threshold ($P < 0.05$) were submitted to STRING (string-db.org, version 12.5) for PPI network enrichment analysis using default settings. Of the 438 decreased and 575 increased genes with known symbols, 394 and 377 were mapped to the STRING database, respectively. Of the total 19,158 genes with known symbols identified by bulk RNA-seq, 15,026 were mapped to the STRING database and used as the statistical background. The biological process terms shown correspond to the genes within each respective cluster. Complete enrichment plots and analysis settings are provided through the data availability link in the manuscript.

For Review Only

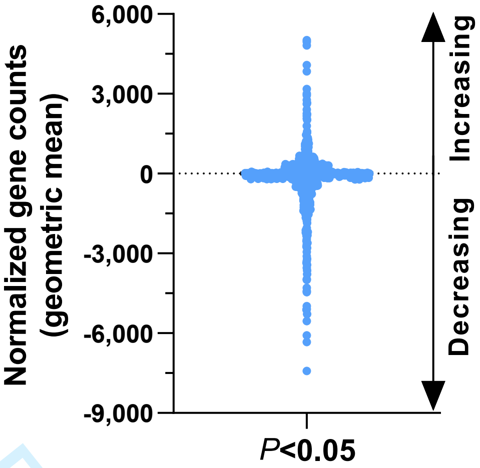


**Figure S4.** Normalized gene counts for the genes associated with increasing sMP burden at a nominal $P < 0.05$, showing a predominance of negatively associated genes among those with higher expression levels.

For Review Only

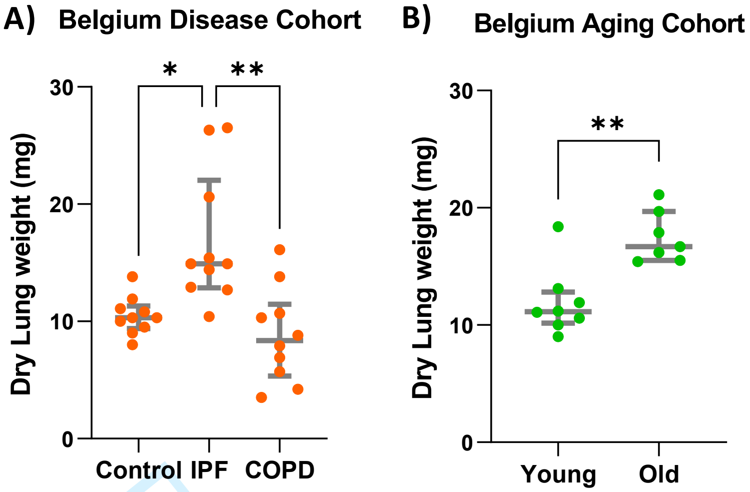


**Figure S5.** Dry lung weight in the samples from **(A)** the Belgium disease cohort and **(B)** the Belgium aging cohort, showing significant differences between groups. Lung samples were oven dried at 50 °C for a week to eliminate water content. **(A)** Kruskal–Wallis test followed by Dunn’s multiple-comparisons ($P < 0.05$, *; 0.01, **). **(B)** Mann–Whitney U test ($P < 0.01$, **). Data are presented as medians with first and third quartiles (Q1–Q3).

For Review Only

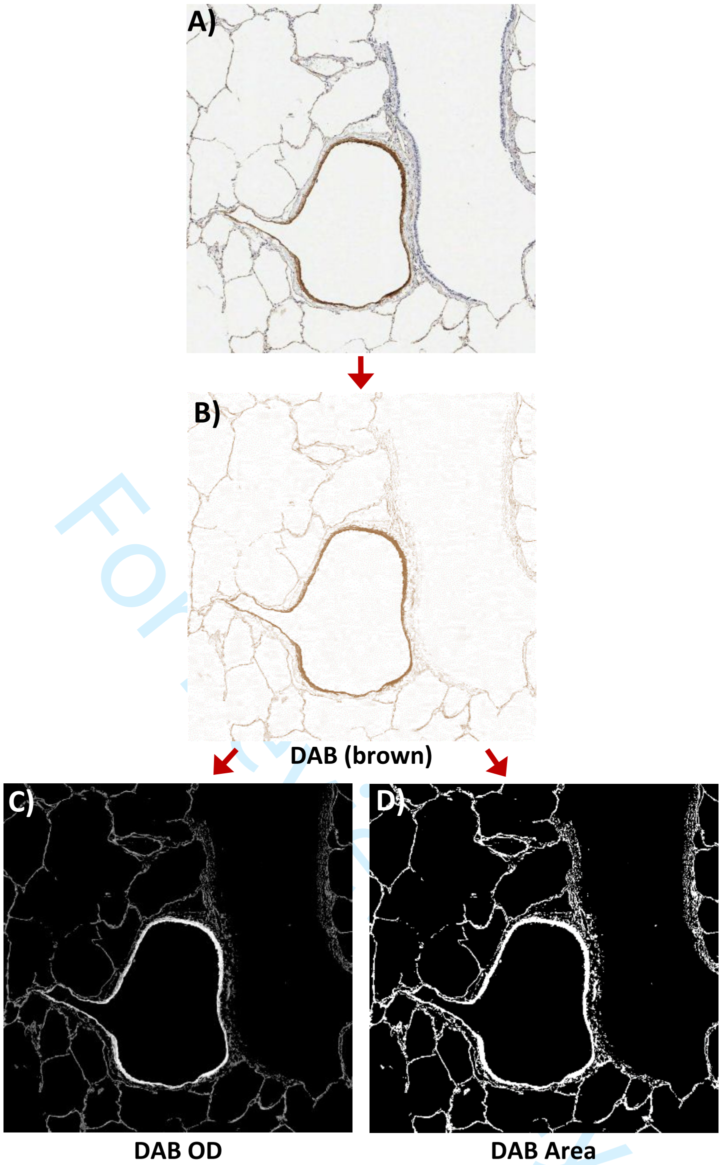


**Figure S6. Immunohistochemistry (IHC) DAB quantification workflow. A)** Representative IHC image at 4× magnification showing COL18A1 DAB staining. **B)** DAB-deconvoluted image generated in ImageJ using a stain vector derived from a representative DAB-positive region and applied consistently across all images. **C)** DAB optical density (OD) and **D)** DAB-positive area mask images. Pixels below a predefined 0.06 OD threshold were set to zero to minimize background noise. The OD values of all pixels and the number of DAB-positive pixels were summed across all images in each sample to obtain the total DAB OD and total DAB-positive area, respectively. Total DAB OD was normalized to the total DAB-positive area to obtain the mean DAB OD per positive pixel. Each tissue section was divided into 10× magnification tiles, and a randomly selected representative set was saved using an automated script in QuPath. Large airways, large blood vessels, and images containing little or no tissue were excluded from the analysis. All images were processed using the same parameters. The complete analysis workflow and scripts are provided in the Supplementary Methods and the data repository link provided in the manuscript.

### SUPPLEMENTRAY METHODS

**Collection of distal lung samples.** Frozen distal lung samples were collected from 56 donors. Five Controls and Five Idiopathic pulmonary fibrosis (IPF) samples were obtained from the NHLBI Lung Tissue Research Consortium (LTRC) at the University of Pittsburgh[1], US (US: Disease cohort), comprising tissue adjacent to pulmonary cancer resections (Control) or surgical biopsies collected for histopathological diagnosis (IPF). Separately, 10 Control, 10 IPF, and 10 chronic obstructive pulmonary disease (COPD) (Belgium Disease cohort), as well as 8 young and 8 aged Control donors (Belgium Aging cohort), were obtained through the University Hospitals Leuven (Ethical approval S63978, S70144) from declined donors unused for transplantation for reasons unrelated to lung disease (Controls), and explanted lungs (IPF, COPD). Samples from the Belgium cohorts were collected as previously described.[2] Briefly, whole lungs were inflated with air until total lung capacity, frozen using liquid nitrogen, and scanned by whole-lung CT (Siemens Somatom; 1.0-mm slice thickness). Frozen lobes were cut into 2-cm-thick transverse slices, from which 1.4-cm-diameter cylindrical cores were collected. Tissue cores subsequently underwent micro CT imaging (SkyScan 1172, Bruker; 10-µm isotropic voxel size), allowing more detailed characterization of distal airways architecture.

**Lung tissue digestion and sMP isolation.** All procedures were performed following standard guidelines for sMP analysis. Briefly, samples were processed under a Class 100 laminar-flow hood using laboratory-grade glassware previously treated with 1 % $HNO_3$ for 24 h, rinsed four times with Milli-Q water, covered with aluminum foil, and oven-dried. All solutions were filtered through 0.47-µm pore-size filters before use, and eleven procedural blanks containing no lung tissue were distributed across the cohorts to monitor potential sMP cross-contamination. A piece of lung tissue of similar dimensions was cut from each lung sample. For the Belgium cohorts, this corresponded to one-third of the sample core. Each sample from the Belgium Disease cohort was divided into three replicates, whereas samples from the Belgium Aging cohort were divided into four replicates. Samples from the US cohort were processed as single pieces. Each tissue piece was placed in a 50-mL clean glass vial, covered with aluminum foil, and oven-dried at 50 °C for one week. Subsequently, 15 mL of 20 % KOH solution was added to each vial, and samples were incubated at 50 °C with gentle shaking. After one week, an additional 15 mL of 20 % KOH solution was added, and samples were incubated for an additional week until no visible traces of lung tissue remained. The resulting solutions were then passed under vacuum filtration through 2.5-cm-diameter fiberglass filters with a 0.6-µm pore size and washed with Milli-Q water. Filters were placed in clean glass Petri dishes and allowed to dry overnight in a closed drawer until further analysis.

**GlowTech visualization and quantification of sMP.** sMP were visualized and quantified using the GlowTech method.[3] Briefly, fiberglass filters from the digested lung samples were placed under a Nikon SMZ 1800 stereomicroscope, excited at 360–380 nm, and imaged using a >415-nm long-pass emission filter at 1.5× magnification to cover the width of the filter in a single field of view. Microparticles and microfibers exhibiting vivid cyan/blue fluorescence, consistent with the appearance of environmentally weathered synthetic plastics, were identified and counted from digital images using GISMP and AI-assisted MagPie™ softwares. Inorganic material and potential

For Review Only

residual organic matter were visible under bright-field microscopy but exhibited weak or no fluorescence and were therefore excluded from the particle count. sMP counts from individual replicates were summed to obtain the total sMP count for each lung sample.

**Quantum Cascade Laser Infrared (QCL-IR) chemical characterization of sMP.** A total of 162 sMP exhibiting intense cyan/blue fluorescence under the Nikon SMZ 1800 stereomicroscope were selected from different filters using ultrathin, high-precision forceps and transferred onto IR-reflective-coated Kevley® slides to enhance IR signal. Individual sMP were analyzed using the Spero® QCL-IR spectral imaging system (Daylight Solutions Inc.), acquiring IR spectra in the 950–1,800 $cm^{-1}$ range from multiple areas of each particle as previously described.[3] This approach enables the analysis of spatially heterogeneous spectral signatures within individual sMP, which may arise from heterogeneous composition, environmental weathering or other surface modifications. The acquired spectra were compared with spectra from 23 virgin synthetic polymer reference standards (PolymerKit 1.0; Hawai‘i Pacific University) and 7 raw textile fibers provided by industry collaborators at Lenzing AG and Archroma. Spectral matching was performed using an in-house Python script (Python Software Foundation) that compares the sequence and relative positions of spectral peaks and valleys between sample and reference spectra and identifies the best-matching reference material.[3] Only spectral matches with the greatest similarity match were considered.

**Scanning electron microscope (SEM) morphological analysis of sMP.** sMP on Kevley® slides were coated with gold–palladium using a sputter coater to improve electrical conductivity and imaged in a Zeiss EVO 10 scanning electron microscope at an accelerating voltage of 20.0 kV and a working distance of about 8.0 mm. Morphological analysis of 48 randomly selected sMP was performed on ImageJ (v.1.54p) to measure the minimum (width) and maximum (length) dimensions of each sMP. Images were spatially calibrated to µm using their scale bar and the “Analyze > Set Scale > Known Distance” function. The width and length of each sMP were then measured using the straight-line tool and the “Analyze > Measure” function. The aspect ratio of each sMP was calculated as the length divided by the width. sMP with an aspect ratio > 8 were classified as long fibers.

**Statistical analysis of associations between sMP and study covariates.** Associations between study variables were initially assessed using pairwise statistical comparisons. Spearman's rank correlation was used for continuous variables, whereas differences in continuous variables between two or more categorical groups were evaluated using the Mann–Whitney U test or Kruskal–Wallis test, respectively. Associations between categorical variables were assessed using Pearson's chi-square test or Fisher's exact test. To evaluate associations independently of the other study covariates, fully adjusted pairwise analyses were subsequently performed using nested regression models. For comparisons involving a continuous variable, linear regression was used, and the independent contribution of the tested predictor was assessed by comparing models with and without that predictor using a partial F-test. For categorical outcomes, binary or multinomial logistic regression was applied, as appropriate, and nested models were compared using likelihood-ratio tests. Each comparison was adjusted for all remaining study variables, excluding the outcome and predictor being tested. Analyses were conducted using pair-specific complete-case observations, and comparisons with fewer than eight complete observations were considered

For Review Only

non-estimable. To visualize the associations between sMP and individual covariates, unadjusted and adjusted plots were generated. For continuous covariates, adjusted partial regression plots were constructed by plotting the residuals obtained after separately regressing sMP and the tested covariate against all remaining covariates. For categorical covariates, adjusted individual sMP values were calculated by adding the residuals from a multivariable linear regression model to the corresponding estimated marginal mean for each category. Individual observations and boxplots were displayed, with whiskers extending to the most extreme observations within 1.5 times the interquartile range. All statistical analyses and graphical representations were performed using R4.6.2. The R scripts and processed data matrices are available through the data availability link provided in the manuscript.

**RNA extraction from lung samples.** RNA from the Belgium Aging cohort was extracted using the miRNeasy Mini Kit (Qiagen). Briefly, ~25 mg of wet tissue from each sample was placed in a 2-mL RNase-free microcentrifuge tube containing 700 µL of QIAzol Lysis Reagent (Qiagen) and homogenized using a tissue homogenizer (ProScientific, Pro25D). Subsequently, 140 µL of chloroform (Sigma, 34854) was added, and samples were thoroughly vortexed, and centrifuged at 12,000 × g for 15 min at 4 °C. The aqueous phase was transferred to a new RNase-free tube, mixed with 525 µL of absolute ethanol (Decon Labs, 2716), and transferred to a RNeasy MiniElute spin column. The column was centrifuged at 8,000 × g for 15 s, then washed with 700 µL of RWT buffer, followed by two washes with 500 µL of RPE buffer. The RWT and the first RPE wash were followed by centrifugation at 8,000 × g for 15 s, and the second RPE centrifugation for 2 min. The column was subsequently centrifuged at maximum speed for 1 min to remove residual buffer. Finally, 30 µL of RNase-free water was added directly to the membrane, and the column was centrifuged at 8,000 × g for 1 min to elute the RNA into a new RNase-free microcentrifuge tube. RNA was stored at -80 °C until further analysis.

**NanoDrop RNA quantity and quality measurements:** Aliquots (0.9 µL) of the extracted RNA samples were measured in a NanoDrop 2000 Spectrophotometer (Thermo Scientific). Nucleic Acids and RNA quantification options were selected in the NanoDrop 2000/2000c software. A blank of RNA-free water was subtracted and base line correction of 340 nm was applied. Total RNA concentration was calculated from the absorbance at A260 nm. Total RNA quality was determined by the A260/A280 and A260/A230 nm quality ratios.

**Bioanalyzer RNA integrity measurements:** RNA integrity was assessed using the RNA 6000 Pico Kit (Agilent, 5067-1513). Briefly, 65 µL of filtered gel solution were mixed with 1 µL of dye solution and centrifuged at 13,000 × g for 10 min. Next, 9 µL of the gel mix were added to the designated G-well of the RNA Pico chip, and primed for 30 s using the syringe plunger of the priming station. Subsequently, 9 µL of the gel mix were added to the remaining G-wells and 9 µL of conditioning solution to the CS-well. Then, 5 µL of the Pico marker were added to the other wells. Last, 1 µL of denatured RNA Pico ladder was added to the ladder well, and 1 µL of the RNA samples was added to the remaining wells. RNA samples were previously diluted to the Pico kit’s detection range using NanoDrop quantification as reference. The chip was vortexed at 2,400 rpm for 60 s in the IKA MS3 Vortexer and analyzed immediately in the Agilent 2100 Bioanalyzer. The Eukaryote Total RNA Pico Series II assay was selected in the Agilent 2100 Expert software (B.02.12 2505). The RNA Integrity Number (RIN) for each sample was assessed by the software based on the electrophoretic profile of the RNA.

For Review Only

**Bulk RNA-seq Library Preparation:** RNA-seq libraries were prepared by the Yale Center for Genome Analysis. Briefly, ribosomal RNA (rRNA) and globin RNA were depleted from the total RNA input using the Watchmaker RNA Library Prep Kit with Polaris Depletion (7BK0002-096). Depletion was performed by hybridizing rRNA and globin RNA to complementary DNA oligonucleotide probes, followed by probe digestion using the Probe Digestion Master Mix. Following RNA fragmentation and priming, first-strand cDNA synthesis was performed using random primers, followed by second-strand cDNA synthesis and A-tailing, during which dUTP was incorporated to preserve strand information. Adapter ligation was then performed using adapters with 3′ T overhangs. Libraries were amplified by PCR using the kit's Equinox Amplification Master Mix, generating strand-specific, reverse-forward (RF) libraries. Indexed libraries that met the required facility’s quality-control criteria were quantified by qPCR using a commercially available kit (KAPA Biosystems), and insert-size distributions were assessed using the LabChip GX system (Revvity). Samples with a library concentration of $\geq$ 0.5 ng/µL were selected for sequencing.

**Sequencing:** RNA libraries were sequenced by the Yale Center for Genome Analysis. Briefly, libraries were normalized to 2.0 nM and loaded onto an Illumina NovaSeq X Series flow cell at an optimized final loading concentration, targeting 35 million passing-filter clusters per sample. Sequencing was performed using 100-bp paired-end reads on an Illumina NovaSeq X Plus system, according to the manufacturer's protocols. Unique dual indexes (10 bp each) were read during the index sequencing cycles following Read 1. An Illumina PhiX control library was spiked into each lane at 0.3% to monitor sequencing quality. Signal intensities were converted into base calls, filtered, and quality-scored using Real-Time Analysis software (RTA4). Sequencing data were transferred to Yale's high-performance computing cluster for downstream processing. Sample demultiplexing and conversion of base call files (BCL) into FASTQ files were performed using Illumina's BCL Convert software. Data were released when the sequencing error rate was below 2% and the distribution of reads among samples within each lane was within the facility's acceptable tolerance.

**Data processing and analysis:** FASTQ files were processed and analyzed using Partek Flow (Illumina), following their RNA-seq Data Tutorial.[4] Briefly, low-quality base reads were trimmed from the 3′ ends using a minimum end-quality threshold of 35 (Phred score), and reads shorter than 25 bases after trimming were discarded. Trimmed reads were aligned to the *Homo sapiens* hg38 reference genome using the STAR 2.7.8a whole-genome index. Aligned reads were assigned to known transcripts and genes to obtain gene-level read counts using the Partek E/M function with the Ensembl release 115 transcript annotation model, specifying reverse-forward (RF) strand specificity. Quantification used strict paired-end compatibility, required junction reads to match annotated introns, and imposed a minimum overlap of 100 bases between reads and features. Genes with a maximum raw count $\leq$ 1 across all samples were filtered out. Gene-level read counts were normalized across samples using the DESeq2 median-ratio method.[5,6] Similarities and differences in normalized gene counts across samples were visualized by principal component analysis (PCA) using all retained genes. No apparent sample outliers were identified by PCA. Genes associated with sMP burden were identified using Partek Flow's native DESeq2 differential expression analysis, with sMP counts across samples included as a continuous numerical variable and adjusting for categorical age (Young and Old) and sex (Male and Female) variables. Unlike the DESeq2(R) implementation, which estimates size factors internally, Partek Flow's native

For Review Only

DESeq2 implementation requires prior normalization.[7] Genes with geometric means < 1 were excluded before multiple test correction. As only *COL18A1* reached a false discovery rate (FDR) < 0.05, nominal *P* values < 0.05 were used as an exploratory threshold to identify candidate genes associated with sMP burden. Heatmaps showing genes with decreasing ($\log_2(\text{Ratio}) < 0$) or increasing ($\log_2(\text{Ratio}) > 0$) expression with increasing sMP burden were generated in Microsoft Excel. Genes were ranked by *P* value in ascending order (lowest to highest). Z-scores were calculated separately for each gene across samples using normalized gene counts and visualized using a three-color scale with minimum, midpoint, and maximum values of −2, 0, and 2, respectively, corresponding to purple (RGB: 112, 48, 160), grey (RGB: 173, 173, 173), and yellow (RGB: 225, 239, 156). For the young cohort, candidate genes were selected for validation based on low nominal *P* values, high coefficients of determination ($R^2$), and geometric mean gene counts > 200.

**Functional enrichment analysis.** Genes showing decreased or increased expression with increasing sMP burden at nominal *P* values < 0.05 were submitted to STRING (string-db.org, version 12.5) for protein–protein interaction network construction and functional enrichment analysis using default settings. Of the 438 decreased and 575 increased genes with annotated gene symbols, 394 and 377, respectively, were mapped to STRING database. Of the total 19,158 genes with annotated symbols identified in the bulk RNA-seq analysis, 15,026 were mapped to STRING database and used as the statistical background. Networks were clustered using the Leiden algorithm, and the largest clusters were examined for enrichment of GO Biological Process terms. Clusters showing biologically consistent and coherent enrichment patterns were prioritized. Complete enrichment plots and analysis settings are available through the data availability link provided in the manuscript.

**Quantitative polymerase chain reaction (qPCR):** Gene expression of selected genes was measured using the TaqMan™ RNA-to-CT 1-Step Kit (Applied Biosystems, 4392938). TaqMan™ 20× Gene Probes targeting COL18A1 (Hs00181017_m1), PDE4B (Hs00277080_m1), ARRDC4 (Hs00411771_m1), TM4SF1 (Hs01547334_m1), PUS10 (Hs00328708_m1) and DES (Hs00157258_m1) were used. For each reaction, 0.5 μL of the corresponding 20× TaqMan™ Gene Probe, 5 μL of 2× TaqMan™ RT-PCR Mix, and 0.25 μL of 40× TaqMan™ RT Enzyme Mix were combined on ice. Subsequently, 5.75 μL of the reaction mixture and 4.25 μL of RNA sample at 4.71 ng/μL were added to each well of a MicroAmp™ Optical 384-Well Reaction Plate (Applied Biosystems, 4309849), resulting in a final reaction volume of 10 μL containing 20 ng of total RNA per well. Two technical replicates were included per sample. RNA concentrations were determined using NanoDrop quantification. The plate was centrifuged at 2,000 rpm for 2 min at 4 °C and sealed with MicroAmp™ Optical Adhesive Covers (Applied Biosystems, 4360954). Amplification was performed using the QuantStudio™ 6 Pro Real-Time PCR System (Applied Biosystems), with a reaction volume of 10 μL and a heated-lid temperature of 105 °C. The cycle amplification protocol is provided below.

For Review Only

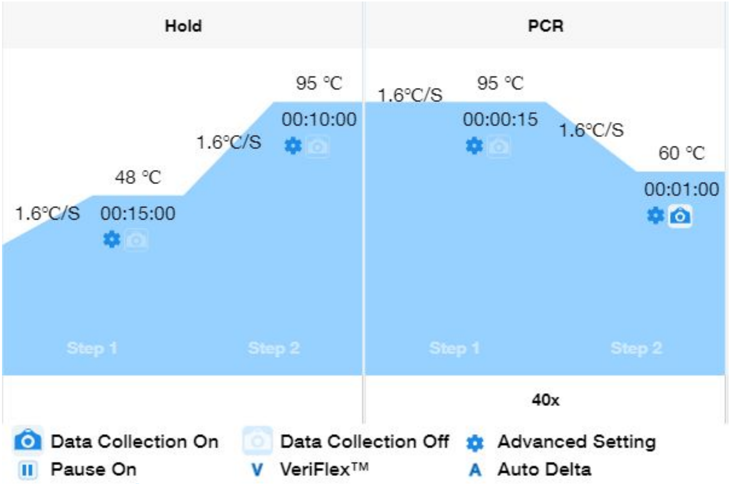


Data acquisition was performed using the Design and Analysis Software v2.8.0 (Applied Biosystems). Relative expression was calculated on Microsoft Excel using the $2^{\wedge}\Delta Cq$ method, with the highest Cq value used as the reference for each target gene. The association between relative expression and sMP burden was evaluated by linear regression, and the coefficients of determination ($R^2$) were calculated in GraphPad Prism 8.0.3.

**Lung tissue fixation.** Approximately one-third of the frozen lung tissue cores from the young cohort samples were cut with a scalpel on an aluminum foil-covered metal surface pre-cooled on dry ice. The tissue pieces were immediately placed in tissue cassettes and immersed in Pen-Fix™ fixative (Epredia, 6101) at 4 °C. After 24 h, the cassettes were rinsed with 70 % ethanol and stored in fresh 70 % ethanol at 4 °C.

**Paraffin embedding and sectioning.** Fixed tissues were processed by the Yale Pathology Tissue Services. Briefly, samples were dehydrated through graded alcohols, cleared in xylene, and infiltrated with paraffin using a Sakura Tissue-Tek VIP E150 tissue processor. The infiltrated tissues were subsequently embedded in paraffin blocks using a Sakura Tissue-Tek TEC embedding center. Consecutive serial sections (5 µm thick) were sectioned using a Thermo Microm HM325 microtome and mounted on Superfrost Plus™ microscope slides (VWR, 48311-703). The sections were baked at 60 °C for 1 h and stored in a slide box at RT.

**Immunohistochemistry (IHC):** Histological sections were deparaffinized in xylene (2 × 5 min) and rehydrated through graded ethanol solutions (100 %, 75 %, and 50 %) and PBS (5 min each). Antigen retrieval was performed using Tris-based Antigen Unmasking Solution (Vector Laboratories, H-3301) at 95 °C for 20 min. The slides were then allowed to cool at 4 °C until the retrieval solution reached 37°C. Following antigen retrieval, sections were washed in PBS for 5 min, blotted around the tissue with absorbent paper, and circled using an ImmEdge Hydrophobic Barrier (PAP) Pen (Vector Laboratories, H-4000). Sections were incubated with BLOXALL® Endogenous Blocking Solution for peroxidase and alkaline phosphatase (Vector Laboratories, SP-6000) for 10 min at room temperature (RT), washed in PBS for 5 min, and subsequently incubated with 2.5 % Normal Horse Serum Blocking Solution (Vector Laboratories, S-2012) for 1 h at RT. Anti-COL18A1 (Abcam, ab275746), anti-PDE4B (Thermo Scientific, MA5-25677), and anti-TM4SF1 (Abcam, ab322342) primary antibodies were diluted 1:4,000, 1:150, and 1:1,000,

For Review Only

respectively, in Normal Horse Serum Blocking Solution. Sections were incubated overnight at 4 °C with 50–100 µL of the appropriate primary antibody solution. Negative-control sections were incubated with Normal Horse Serum Blocking Solution without primary antibody. All sections were incubated in a humidified chamber. After two washes in PBS (10 min each), sections were incubated for 1 h at RT with the appropriate ImmPRESS® HRP polymer reagent (Vector Laboratories): Horse Anti-Mouse IgG (MP-7402) or Horse Anti-Rabbit IgG (MP-7401), according to the host species of the primary antibody. Sections were washed in PBS (2 x 10 min) and developed using ImmPACT® DAB Peroxidase Substrate (Vector Laboratories, SK-4105) for 10, 1, 7, or 10 min at RT for COL18A1, PDE4B, TM4SF1, or negative control, respectively. The chromogenic reaction was stopped by immersing the slides in PBS. Sections were rinsed in distilled water and counterstained with 50 % (v/v) Gill No. 1 Hematoxylin Solution (Sigma-Aldrich, GHS132) in distilled water for 30 s, followed by rinsing under running tap water for 5 min. Sections were then dehydrated through graded ethanol solutions (50 %, 75 %, and 100 %; 2 min each), cleared in xylene for 5 min, and air-dried for 2 min. Coverslips (22 × 22 mm, No. 1.5; Global Scientific, 1404-15) were mounted in VectaMount® Express Mounting Medium (Vector Laboratories, H-5700) and air-dried. Slides were scanned using an Aperio AT2 digital slide scanner (Leica) at 20× magnification.

**IHC image analysis.** Whole-slide images were opened in QuPath v0.7.0. Tissue sections were outlined using the polyline annotation tool and subdivided into multiple tiles at 10× or 20× magnification using an automated script. Randomly selected tiles were saved, excluding large airways, large veins, and areas containing little or no tissue. An ImageJ v1.54p macro was developed to perform DAB color deconvolution, quantify total DAB optical density (OD) and positive pixel count across all retained images. The DAB stain vector was derived from a representative DAB-positive region using the *Image > Color > Color Deconvolution > From ROI > Show matrices* function. The resulting stain vector was incorporated into the macro and applied consistently across all images. Following color deconvolution, the DAB channel was converted into a 32-bit OD image and an 8-bit binary mask DAB-positive pixels image. Minimum and maximum OD thresholds of 0.06 and 5.00, respectively, were applied to exclude background-level and extreme pixel values. The macro summed the OD values of pixels within each image and aggregated values across all retained images for each sample. Separately, the number of DAB-positive pixels was summed across all binary mask images to obtain the total DAB-positive area per sample. The total DAB OD was normalized by the total DAB-positive pixels to provide the mean DAB OD per DAB-positive pixel. The mean OD per pixel obtained from negative control sections processed without primary antibody incubation was subtracted. The resulting normalized values were plotted against sMP burden to assess trends. Analyses performed at 10× and 20× magnification showed nearly identical trends. Only the 10× results are presented in the manuscript because this analysis encompassed a greater proportion of tissue per image while retaining sufficient detail. Separately, heatmap images and violin plots of pixel-wise DAB optical density distribution were generated for the 10× magnification image closest to the corresponding sample mean of a sample with low and an sample with high sMP burden using a custom-developed ImageJ macro to highlight spatial COL18A1 staining intensity distribution differences. The complete analysis workflow, QuPath scripts, and ImageJ macros are available in the data repository linked in the manuscript.

For Review Only

**Statistics.** Plots and statistical analyses were performed using GraphPad Prism 8.0.3. Data are presented as medians with first and third quartiles. Data distributions were assessed for normality, and parametric or non-parametric tests were applied accordingly. The specific statistical tests used are indicated in the corresponding figure captions. All statistical analyses are available in the data availability link provided in the manuscript.

### REFERENCES


1. Kusko RL, Brothers JF II, Tedrow J, et al. Integrated Genomics Reveals Convergent Transcriptomic Networks Underlying Chronic Obstructive Pulmonary Disease and Idiopathic Pulmonary Fibrosis. *Am J Respir Crit Care Med*. 2016;194(8):948-960. doi:10.1164/rccm.201510-2026OC

2. McDonough JE, Ahangari F, Li Q, et al. Transcriptional regulatory model of fibrosis progression in the human lung. *JCI Insight*. 2019;4(22). doi:10.1172/jci.insight.131597

3. Deheyn DD, Jeuris I, Dougherty A. Analysis of small microparticles from snow in Park City, Utah (USA): How much of it is plastic? *Micropl&Nanopl*. 2026;6(1):53. doi:10.1186/s43591-026-00206-4

4. Bulk RNA-Seq | Partek. October 8, 2024. Accessed October 9, 2026. https://help.partek.illumina.com/partek-flow/tutorials/bulk-rna-seq

5. Anders S, Huber W. Differential expression analysis for sequence count data. *Genome Biol*. 2010;11(10):R106. doi:10.1186/gb-2010-11-10-r106

6. Love MI, Huber W, Anders S. Moderated estimation of fold change and dispersion for RNA-seq data with DESeq2. *Genome Biol*. 2014;15(12):550. doi:10.1186/s13059-014-0550-8

7. DESeq2(R) vs DESeq2 | Partek. October 8, 2024. Accessed October 9, 2026. https://help.partek.illumina.com/partek-flow/user-manual/task-menu/differential-analysis/deseq2-r-vs-deseq2


For Review Only
